# Developmentally informed protein profiling identifies opposing ASCL1/HTR3A and ERBB2/3 signatures associated with biologically and clinically distinct neuroblastoma phenotypes

**DOI:** 10.64898/2026.12.16.774513

**Authors:** Lukas Sourada, Bela Stejskalova, Kristyna Polaskova, Renata Veselska, Jaroslav Sterba, Jakub Neradil, Jan Skoda

**Affiliations:** Department of Experimental Biology, Faculty of Science, Masaryk University, Brno, Czech Republic; International Clinical Research Center, St. Anne’s University Hospital, Brno, Czech Republic; Department of Pediatric Oncology, University Hospital Brno and Faculty of Medicine, Masaryk University, Brno, Czech Republic

**Keywords:** neuroblastoma, sympathoadrenal development, tumor heterogeneity, developmental cell states, ASCL1, HTR3A, ERBB3, ERBB2, stem-like properties, post-transcriptional regulation

## Abstract

**Background:** Neuroblastoma exhibits remarkable inter- and intratumoral heterogeneity that reflects disrupted developmental programs of the sympathoadrenal lineage. Recent single-cell transcriptomic studies have identified multiple transient cell states during adrenal development. However, whether these developmental identities are recapitulated at the protein level and translated into molecular heterogeneity of neuroblastoma remains unclear.

**Methods:** We systematically profiled 20 developmental markers by immunoblotting across a panel of 20 neuroblastoma cell lines, with a particular focus on ASCL1, HTR3A, ERBB3, and ERBB2. Clinical associations were evaluated in annotated patient datasets, while phenotype-associated traits were assessed using proliferation, migration, clonogenicity, and sphere-formation assays, together with tumorigenicity studies in NSG mice. Finally, BET bromodomain inhibition with JQ1 was used to suppress ASCL1 and assess its biological roles, including effects on HTR3A expression, whereas HTR3A was independently manipulated using RNA interference and lentiviral overexpression.

**Results:** Comprehensive protein profiling revealed two opposing, coordinated expression signatures, the ASCL1-high and ERBB2/3-high states, corresponding to biologically distinct tumor identities and associated with clinicopathological characteristics. Functionally, ASCL1-high neuroblastoma cells exhibited enhanced clonogenicity and sphere-forming capacity, indicating enrichment of stem-like traits, a finding further corroborated by enhanced tumorigenicity in NSG mice. Mechanistically, pharmacological BET bromodomain inhibition selectively impaired sphere-forming capacity in ASCL1-high models, although proliferative responses were not limited to this signature, highlighting a particular vulnerability of the ASCL1-high program. JQ1-mediated ASCL1 suppression was accompanied by a rapid decrease in *HTR3A* transcripts, supporting a possible transcriptional link between ASCL1 and *HTR3A*. Remarkably, despite pronounced perturbation of *HTR3A* transcript levels following pharmacological inhibition, RNA interference, and lentiviral overexpression, no corresponding change in HTR3A immunoreactivity was detected, suggesting tight post-transcriptional buffering of HTR3A protein levels in neuroblastoma cells.

**Conclusion:** Together, these findings provide new insight into the developmental and regulatory mechanisms underlying neuroblastoma heterogeneity and nominate ASCL1 and HTR3A proteins as promising candidates for future patient risk stratification studies.

## INTRODUCTION

Neuroblastoma (NB) is the most common extracranial pediatric solid tumor characterized by an extremely variable clinical course, ranging from spontaneous regression to highly aggressive, refractory disease with early metastasis and poor survival rate of ∼50% [1–4]. The broad spectrum of clinical behavior reflects the diversity of genetic and biological variables that have been used to define NB risk groups [1,4,5]. While NB represents ∼8% of all pediatric cancers, it is responsible for ∼15% of cancer deaths in children, highlighting its aggressiveness [2,3,6]. Importantly, even within the same risk group, the outcomes of patients may greatly vary [1,3,7].

Decades of research have culminated in efforts to integrate NB etiology, intertumor heterogeneity, and expression signatures. Recent advances in single-cell transcriptomics (scRNA-seq) have significantly improved our understanding of NB molecular and clinical heterogeneity, providing insights into its neural crest developmental origins [8–12]. These are undeniably linked to disrupted proliferation, differentiation, cell death, and cell signaling [12–15]. NB usually arises from neural crest derivatives, namely, adrenal medulla or paraspinal symphathetic ganglia [6,12,15]. Although scRNA-seq studies have implicated particular cell populations along the neural crest-to-adrenal medulla differentiation trajectory (i.e., bridge cells, sympathoblasts, or Schwann cell precursors, SCPs) as potential cells of origin for neuroblastoma, its exact cellular origin remains unclear, as do specific development-associated transitions and signaling pathways underlying NB tumorigenesis [10–12,16,17]. Similarly, the implications of prominent markers of developmentally linked cellular phenotypes for NB cell plasticity and patient prognosis remain largely unexplored [4,14,18–20]. According to recent findings, there are likely multiple cellular and molecular types of NB that arise from cells at different stages of development and with varying degrees of differentiation [10,11,17,18,21]. Candidate cell populations include transient sympathoadrenal progenitors, such as bridge and connecting progenitor cells, characterized by expression of achaete-scute family bHLH transcription factor 1 (ASCL1), a master transcription factor in sympathoadrenal development, or 5-hydroxytryptamine (serotonin) receptor 3A (HTR3A), a subunit of the pentameric ligand-gated ion channel. We previously showed that serotonin-mediated negative paracrine feedback is essential for proper adrenal development, whereby chromaffin cells secrete serotonin to restrain the proliferation of HTR3A-expressing progenitors [16]. Conversely, such paracrine crosstalk among individual progenitor cells may be vulnerable to disruption, highlighting the potential role of HTR3A and serotonin signaling in NB pathogenesis [16,22,23].

Given the extensive NB heterogeneity, there is an urgent need for identification of novel biomarkers that would better reflect disease etiology, enabling more precise patient risk stratification (particularly for *MYCN* non-amplified cases) to improve treatment decisions [1,3,10,24,25]. In this study, we leveraged recent scRNA-seq studies to systematically investigate whether developmental signatures of the sympathoadrenal lineage are recapitulated at the protein level in NB and whether they reflect its clinical and phenotypic heterogeneity. We explored markers spanning sympathoadrenal developmental trajectories, with particular emphasis on ASCL1, HTR3A, erb-b2 receptor tyrosine kinase 3 (ERBB3), and erb-b2 receptor tyrosine kinase 2 (ERBB2), together with selected stemness-associated factors, across a broad panel of 14 patient-derived and 6 established NB cell lines. We integrated protein profiling with clinical parameters and functional characterization of aggressive and stem-like traits to pinpoint developmentally informed candidate markers relevant to NB heterogeneity, with potential implications for patient risk stratification. By dissecting and functionally validating the biological relevance of the candidate ASCL1/HTR3A axis using pharmacological and genetic perturbations, we uncovered previously unrecognized aspects of HTR3A expression regulation in NB cells. Overall, this study bridges single-cell developmental trajectories and protein-level NB heterogeneity, providing a framework for understanding how developmentally aligned tumor programs may shape clinically relevant phenotypes. Our findings identify ASCL1 and HTR3A as promising candidates for a large-scale study to validate their potential in improving NB risk stratification and therapy.

## MATERIALS AND METHODS

### Cell cultures

The following established human NB cell lines were used in this study: (i) *MYCN/MYC*-non-amplified SH-SY5Y (#94030304; purchased from ECACC) and GIMEN (CVCL_1232; a kind gift of Prof. Lumír Krejčí, Masaryk University, Brno, Czech Republic); (ii) *MYCN*-amplified SK-N-BE(2) (#95011815; purchased from ECACC) and LAN-1 (CVCL_1827; a kind gift of Prof. Lumír Krejčí); (iii) *MYC*-amplified CHLA-15 (CVCL_6594) and CHLA-20 (CVCL_6602) obtained from the COG/ALSF Childhood Cancer Repository (kindly provided by Dr. Michael D. Hogarty, Children’s Hospital of Philadelphia, PA, USA). The NB panel was further complemented with 14 in-house patient-derived cell lines, four high risk (HR) and ten non-high risk (non-HR, low or intermediate risk; **Supplementary Table 1**), established from tumor tissue samples of NB patients of the Department of Pediatric Oncology, University Hospital Brno, as previously described [16], with written informed consent obtained under the research projects (IGA MZCR NR/9125-4, AZV MZCR 15-34621A, and MU 0829/2018) approved by Masaryk University’s research ethics bodies (approval no. 23/2005, 26/08/2014, and EKV-2018-075, respectively). In addition, the human embryonic kidney cell line HEK293T (CVCL_0063; a kind gift of Dr. Michal Šmída, Masaryk University, Brno, Czech Republic) served as a positive control in some experiments.

NB cell lines were cultured in a 1:1 mixture of DMEM/Ham’s F-12 medium (#LM-D1224) supplemented with 10% (CHLA-15, CHLA-20) or 20% fetal calf serum (#FB-1101), 1% of nonessential amino acids (#XC-E1154), 2mM L-glutamine (#XC-T1715), 100 IU/mL penicillin, and 100 μg/mL streptomycin (#XC-A4122; all from Biosera, Nuaillé, France). For CHLA-15 and CHLA-20 cell lines, medium was further supplemented with 1× ITS-X (#51500056; Gibco, ThermoFisher Scientific, Waltham, MA, USA). HEK293T cells were cultured in DMEM Low Glucose medium (#PM-D1105; Biosera) supplemented with 10% fetal calf serum, 2mM L-glutamine, 100 IU/mL penicillin, and 100 μg/mL streptomycin. The cells were maintained under standard conditions in surface-treated cell culture flasks (#70075; SPL Life Sciences, Naechon-myeon, South Korea) at 37 °C in a humidified 5% CO2 atmosphere and subcultured 1–2 times weekly. The authenticity of all cell lines was verified by STR profiling (Generi Biotech, Hradec Králové, Czech Republic) and mycoplasma contamination was routinely tested via PCR [26].

### RT-qPCR

Cells were seeded on Petri dishes (#20101; SPL Life Sciences). After reaching >70% confluence 2–3 days later, cells were lysed and homogenized and total RNA was extracted using the GenElute™ Mammalian Total RNA Miniprep Kit (#RTN350) with further DNAse I treatment (On-Column DNase I Digestion Set, #DNASE70; both Sigma-Aldrich, Merck, Darmstadt, Germany) to eliminate genomic DNA contamination. Reverse transcription was performed in 100 μl reaction volumes using M-MLV (2.5 U/μl; #M024; Top-Bio, Prague, Czech Republic) and oligo-dT priming (2.5μM; Elisabeth Pharmacon, Brno, Czech Republic), with equal amounts of RNA for all samples of reaction mixture (25 ng/μl), including 10mM DTT and 500μM of each dNTP (#M024; Top-Bio). Reaction was conducted on TAdvanced 96 G thermal cycler (Biometra, Analytik Jena, Jena, Germany) at 37 °C for 60 minutes, with a final enzyme denaturation step at 80 °C for 15 minutes.

Quantitative PCR was performed in 10 μl reaction volumes using the KAPA SYBR® FAST qPCR Kit (#KK4618; Kapa Biosystems, Wilmington, MA, USA) with primers (200nM in reaction) listed in **Supplementary Table 2**. Reaction was conducted on MicroAmp™ Fast Optical 96-Well Reaction Plate (#4346907) using 7500 Fast Real-Time PCR System and 7500 Software v.2.0.6 (all Life Technologies, Carlsbad, CA, USA). The thermal profile involved an initial denaturation at 95 °C for 5 minutes, followed by 40 cycles of 95 °C for 3 s (denaturation) and 60 °C for 45 s (annealing/extension). Fluorescence was recorded during the 60 °C step. A final melting curve was generated to verify product specificity. The expression of individual genes was assessed using technical triplicates from three biological replicates of each cell line. SH-SY5Y reference cell line served as calibrator between plates.

Relative quantification was done by the comparative (ΔΔCт) method, as described by Livak and Schmittgen (2001) – after normalization to heat shock protein gene *HSP90AB1*, serving as the endogenous reference control (ΔCт(GOI) = Cт(GOI)− Cт(reference)), mean ΔCт of all three biological replicates across the whole panel of 20 cell lines was subtracted and fold changes in expression were calculated as 2^-ΔΔCT^. Finally, hierarchical clustering tool using one minus Pearson correlation metric with linkage method: average was used to generate heatmap, for which the relative log2 fold-change values were scaled from 0 to 1 for each respective marker and transformed to color scheme (0-1).

### Western blotting and immunodetection

Cells were seeded on Petri dishes (#20101; SPL Life Sciences). After reaching >70% confluence 2–3 days later, whole-cell extracts were collected using RIPA lysis buffer (2 mM EDTA, 1% IGEPAL® CA-630, 0.1% SDS, 8.7 mg/ml sodium chloride, 5 mg/ml sodium deoxycholate, 50 mM Tris-HCl) supplemented with cOmplete™ Mini Protease Inhibitor Cocktail (#11836170001) and PhosSTOP (#4906837001; both Roche, Basel, Switzerland). After sample denaturation at 95 °C for 5 min using Laemmli sample buffer, equal amounts of total proteins for all samples in one experiment (10–20 μg, based on particular experiment) were loaded into 10% polyacrylamide gels (except for 8% gels used for nestin detection). Cell lines were divided into 2 gels, with SH-SY5Y samples serving as a calibrator between the gels. To estimate molecular weight, monitor electrophoresis and transfer efficiency, prestained protein standards (Precision Plus Protein™ Dual Color Standards, #1610394; Bio-Rad Laboratories, Hercules, CA, USA) were included in first and last well of the gel. After electrophoretical resolution by SDS-PAGE at 80 V for 30 min, followed by 120 V for 1 h, total proteins were blotted onto methanol-activated PVDF membranes (#1620177; Bio-Rad Laboratories) at 25 V for 30 min – semi-dry transfer (Trans-Blot Turbo Transfer System, #1704150; Bio-Rad Laboratories). The membranes were then blocked with 5% non-fat dry milk (NFM) dissolved in Tris-buffered saline supplemented with 0.05% Tween-20 (#93773; Sigma-Aldrich; TBS-T) for at least 1 h at RT, followed by overnight incubation with the corresponding primary antibody diluted in 5% NFM in TBS-T (list of primary antibodies, including dilutions, is provided in **Supplementary Table 3**). Incubation was performed on rocking platform at 4°C.

The next day, the membranes were washed 3×5 min in TBS-T and incubated for at least 1 h at RT with the respective HRP-linked secondary antibody diluted in 5% NFM in TBS-T: goat anti-rabbit IgG (1:5000; #7074; CST), horse anti-mouse IgG (1:5000; #7076; CST), or mouse anti-goat IgG (1:2500; #sc-2354; SCBT). After additional washing 3×5 min in TBS-T, proteins were visualized by 5min incubation with Amersham ECL™ Prime Western Blotting Detection Reagent (#RPN2236; Cytiva, Marlborough, MA, USA), using the Azure C600 imaging system (Azure Biosystems, Dublin, CA, USA) for chemiluminescence detection. Protein band densities were quantified using the gel analysis tool in ImageJ (Fiji) software v. 2.1.0/1.53c (NIH, Bethesda, MD, USA) and normalized to the loading control (GAPDH) probed on the same membrane. For each cell line, relative quantification of individual proteins was done on three biological replicates, with normalized SUM density (normalization to a sum of all TARGET/GAPDH values in a replicate as previously described [28]. Finally, hierarchical clustering was performed using one minus Pearson correlation as the distance metric and average linkage. Mean protein expression values were min–max scaled to a 0–1 range for each respective protein and visualized as a heatmap. Additionally, Pearson correlation (similarity) matrices were generated for protein markers and cell lines, with correlation coefficients (r) displayed on a color scale ranging from –1 to +1 and hierarchically clustered using the same approach.

### Survival analysis

For single-gene survival analysis, the R2 Genomics Analysis and Visualization Platform (http://r2.amc.nl) was utilized. Kaplan-Meier overall survival curves were generated from a publicly available Kocak bulk RNA-seq dataset (GSE45547) comprising 476 annotated NB samples with *ASCL1* and *ERBB3* expression data. Based on *MYCN* amplification status, different subcohorts of the dataset were analyzed separately (all *vs MYCN*-non-amplified vs *MYCN*-amplified NB tumors). High *vs* low gene expression groups were established using the first *vs* last quartile cutoff mode, with a minimal group size of 15 patients.

### Colony-formation assay

Cells were harvested and dissociated into single-cell suspension by Accutase (#RTL-007-100ML; Biosera), resuspended in standard DMEM/F12 complete medium supplemented with FBS), and seeded in technical triplicates into 6-well plates (#30006; SPL Life Sciences) at 200 cells per well in 2 ml of medium. Three biological replicates were analyzed per cell line. After 7 days of cultivation, glutamine was replenished by adding 1 ml of fresh medium. Colony-formation capacity was assessed after 14 days of cultivation. Colonies (>50 cells) were quantified from whole-well scans using IncuCyte® SX1 imaging software (Sartorius, Göttingen, Germany). Prior to quantification, a cell line-specific diameter cut-off corresponding to colonies of approximately 50 cells was established by examining multiple representative images across wells. The predefined cut-off was subsequently applied to automated colony identification and counting, followed by manual verification of detected objects. Diameter cut-offs were 275 μm for SK-N-BE(2), 625 μm for GIMEN, 1 900 μm for NBL-34, and 1 700 μm for NBL-38. For each biological replicate, colony numbers were averaged across three technical replicates.

### Sphere-formation assay

Cells were harvested and dissociated into single-cell suspension by Accutase (#RTL-007-100ML; Biosera) and resuspended in a defined DMEM/F12 based serum-free medium supplemented with 1× B-27 supplement w/o vitamin A (#12587-010; Gibco), 20 ng/mL FGF2 (#SRP4037; Sigma-Aldrich), and 10 ng/mL EGF (#E9644; Sigma-Aldrich). Cells were then serially diluted into ultra-low attachment 96-well plates (#3474; Corning, Sigma-Aldrich) to reach final cell densities of 1000, 200, 100 and 50 per well. Five technical replicates of each cell density were included per cell line and each of the three biological replicates. Every three days, growth factors were replenished by addition of fresh defined medium. After 7 days, the number of neurospheres ≥50 μm in diameter was determined for each well of cell density of 100 cells per well using an IncuCyte® SX1 imaging software (Sartorius). Additionally, for cell density of 200 or 1000 cells per well, diameter of 5 representative spheres of each biological replicate of each cell line was recorded.

### Cell growth analysis

Cells were seeded in 8 technical replicates into 96-well plates (#30096; SPL Life Sciences) at a density of 1000 cells per well in 200 μl of culture medium. From the day after seeding onwards, the proliferation activity of cells was assessed by analyzing cell confluence in each well using IncuCyte® SX1 live-cell imaging system (Sartorius), with scans performed continuously every 6 h over a 96-h period to monitor cell growth continuity. In each individual well, population doubling times were computed from cell confluence measurements in logarithmic phase of growth (∼24–72h time points) using Doubling Time tool (https://www.doubling-time.com/compute.php). For each biological replicate, population doubling time was calculated as an average value from 8 technical replicates. Finally, relative growth rate was calculated as the ratio of population doubling time of individual cell lines and SH-SY5Y reference cell line. Three biological replicates were included per cell line.

### Cell migration analysis

Cells were seeded in 3 technical replicates into 24-well plates (#30024; SPL Life Sciences) at a density of 1.5 × 10^5^ cells per well in 750 μl of complete culture medium. After reaching >90% confluence, the medium was replaced with reduced-serum medium (0.05% instead of 20%) to minimize the contribution of cell proliferation to wound closure. After 48 h, a linear scratch was created across the center of the confluent monolayer using a sterile 200μl pipette tip. Detached cells and debris were removed by washing with PBS, and fresh reduced-serum medium was carefully added to the wells. Wound closure in individual wells was monitored using IncuCyte® SX1 live-cell imaging system (Sartorius), with images acquired every 8 h for 112 h. Three biological replicates were analyzed per cell line. The captured images were analyzed using the ImageJ (Fiji) software plug-in Wound Healing Size Tool (NIH). Average scratch diameter across the whole scratch area (scratch width) was determined by automatic image analysis of Image Sequence, and wound closure (%Area) was calculated relative to the initial scratch area (t=0). Cell migration rates in μm/h were estimated by linear regression of the scratch width data.

### *In vivo* tumorigenicity assay

Cells were harvested, enzymatically dissociated, and a single-cell suspension of 1×10^6^ cells in 100 μl of pure (serum-free) DMEM/F12 medium (#LM-D1224; Biosera) was injected subcutaneously into the back of 7–11-week-old NSG (NOD/ShiLtSz-*scid*/*Il2rγ*^null^) mice. The sample size of 3–6 animals per cell line was tested in accordance with the reduction principle. All animal experiments were conducted in accordance with studies (MSMT-4408/2016-6; MSMT-41139/2020-3) approved by the Institutional Animal Care and Use Committee of Masaryk University and registered by the Ministry of Education, Youth and Sports of the Czech Republic as required by national legislation. The mice were examined every three days over the period of 4 months for the presence of subcutaneous tumors. After the development of a NB xenograft (tumor volume of 500 mm3) or after 4 months, the experiments were terminated and the mice were sacrificed and surgically examined. The tumors were excised and photographed with scale attached.

### Treatments and Cell viability assays

To target ASCL1 expression, (+)-JQ1 (thieno-triazolo-1,4-diazepine; #SML1524; Sigma-Aldrich) was used. Firstly, sensitivity to JQ1 treatment was assessed by measuring proliferation and metabolic activity of treated cells relative to corresponding untreated (DMSO) controls. The cells were seeded into 96-well plates (#30096; SPL Life Sciences) at a density of 1500 cells (SH-SY5Y, NBL-38) or 1000 cells (GIMEN) per well in 100 μl of complete culture medium. Drug treatment was performed after 24 hours by the addition of 100 μl of fresh medium with JQ1 to reach its final concentrations from 300 pM to 30 μM per well (with 5 technical replicates for each concentration).

The proliferation activity was analyzed by measuring cell confluence in each well using an IncuCyte® SX1 live-cell imaging system (Sartorius), with scans performed continuously every 6 h over a 120-h period, following the day after seeding. The metabolic activity was assessed by MTT assay, which was performed after a 5-day drug treatment incubation period by adding 3-[4,5-dimethylthiazol-2-yl]-2,5-diphenyltetrazolium bromide (#M2128; Sigma-Aldrich) into each well to reach a final concentration of 455 μg/ml. After 3 hours of incubation under standard conditions, the medium was aspirated, and the formazan crystals were solubilized with 200 μl of DMSO. Subsequently, the absorbance of each well was measured at 570 nm with a reference absorbance at 620 nm wavelength using a Sunrise Absorbance Reader (Tecan, Männedorf, Switzerland). Half maximal inhibitory concentrations (IC50) were calculated for individual cell lines via non-linear regression with variable slope using GraphPad Prism 8.1.1 software (GraphPad Software, San Diego, CA, US), with individual tested concentrations normalized to untreated control cells. Determined parameters were then used to calculate absolute IC50 values according to the following formula: relative IC50*(((50-top)/(bottom-50))^(−1/hill slope)). To evaluate the effects of JQ1 treatment on sphere-formation capacity, cells were treated with 100nM JQ1 for 7 days, using the same assay protocol as described above (for details, see section Sphere-formation assay).

To evaluate the expression changes upon JQ1 treatment, cells were seeded on Petri dishes (#20060; SPL Life Sciences). After reaching >70% confluence next day, cells were treated with 100nM (+)-JQ1 (∼5-day-IC50 for SH-SY5Y; #SML1524; Sigma-Aldrich), with corresponding DMSO controls included paralelly. Fresh JQ1 was then added regularly (every 4 hours during first 12 hours, then twice a day) to the cultivation medium to partially compensate its degradation given short half life of ∼30–60 minutes [29]. RNA lysates were collected after 8 hours, 24 hours and 4 days of treatment, respectively. Protein lysates were collected after 24 hours and 4 days of treatment. Subsequent expression analyses were performed as described above (RT-qPCR, Western blotting and immunodetection), with relative quantification done on three or four biological replicates always normalized to corresponding untreated DMSO control cells.

### *In silico* analysis of ASCL1 binding sites

Potential transcription factor binding sites within the promoter region of *HTR3A* gene were predicted using the JASPAR online interface available at https://jaspar.elixir.no/ [30]. Within the JASPAR CORE collection, we utilized the following position frequency matrices for human ASCL1 representing its binding motifs: Matrix ID MA1100.1, MA1100.2, MA1100.3, MA1631.1, and MA1631.2. Next, motif scanning (PWMScan) was performed on *HTR3A* promoter sequence (GRCh38/hg38_ENST00000299961.5, range=chr11:113975500-113990310) applying these matrix models. A relative profile score threshold of 0.9 was applied to define high-confidence functional binding sites.

### RNA interference

For RNA interference experiments, Silencer™ Select Negative Control No. 1 siRNA (siNC1; #4390843), Negative Control No. 2 siRNA (siNC2; #4390846), and GAPDH Positive Control siRNA (siGAPDH; #4390850), together with three Silencer™ Pre-Designed siRNAs targeting HTR3A (#AM16708; #1, ID 1989; #2, ID 2084; #3, ID 105417), were obtained from Ambion (ThermoFisher Scientific). Lyophilized siRNAs were reconstituted in nuclease-free water at a stock concentration of 100 μM.

For expression analyses, SH-SY5Y and HEK293T cells were seeded into 6-well plates (#30006; SPL Life Sciences) in 2 mL of complete culture medium at densities adjusted to reach approximately 30–50% confluence at the time of transfection. Next day, cells were transfected with 50 pmol siRNA per well using the LipoJet™ In Vitro Transfection Kit (#SL100468; SignaGen Laboratories, Frederick, MD, USA) according to the manufacturer’s short siRNA transfection protocol. Briefly, siRNA was diluted in 200 μL of 1× LipoJet™ Transfection Buffer, followed by addition of 4 μL LipoJet™ reagent. The mixture was briefly vortexed, incubated for 10 min at room temperature to allow complex formation, and added dropwise to cells maintained in complete medium containing serum and antibiotics. After 3 days, parallel cultures were harvested for protein and mRNA isolation. The remaining cells were passaged, diluted to prevent excessive confluence, and transfected again under identical conditions. After a further 3 days, mRNA and protein were isolated. Expression of the indicated targets was assessed by qRT-PCR and western blotting, as described above.

### Lentiviral transduction

SH-SY5Y, SK-N-BE(2), GIMEN, NBL-38, and NBL-40 cells were seeded into 12-well plates (#30012; SPL Life Sciences) at cell line-specific densities adjusted to reach approximately 50% confluence at the time of transduction. Culture medium was replaced with complete medium containing 10 μg/mL polybrene (#sc-134220; SCBT) 2 h before addition of lentiviral particles. Cells were transduced with lentiviral particles encoding C-terminally mGFP-tagged human HTR3A (transcript variant 1, NM_213621) in the pLenti-C-mGFP-P2A-Puro vector (#RC221882L4V; OriGene Technologies, Rockville, MD, USA) at a multiplicity of infection (MOI) of 20 or with the corresponding mGFP control particles (#PS100093V; OriGene Technologies) at an MOI of 10. Untransduced cells were included as selection controls. Following overnight incubation, the virus-containing medium was replaced with fresh complete medium. Cells were subsequently passaged and subjected to two 5-day rounds of puromycin (#sc-108071A; SCBT) selection at 1 and 2 μg/mL, respectively, separated by recovery and expansion in drug-free medium. Stable puromycin-resistant pooled populations were then maintained without continuous selection, with 1.5 μg/mL puromycin applied every third passage.

To verify the presence of transgene-derived sequences, genomic DNA was isolated from representative SK-N-BE(2) and GIMEN pooled populations using the GenElute™ Mammalian Genomic DNA Miniprep Kit (#G1N70; Sigma-Aldrich). Endpoint PCR was performed in 20-μL reactions containing 10 μL of 2× PPP Master Mix (#P124; Top-Bio), 200 ng genomic DNA, and 0.3 μM of each sequence-specific primer detecting the expected inserts. Primer sequences were as follows: *HBB* control, 5′-ATACAATGTATCATGCCTCTTTGCACC-3′ and 5′-GTATTTTCCCAAGGTTTGAACTAGCTC-3′; *HTR3A*, 5′-AGGAAGCCAACCACCGTATC-3′ and 5′-GTCCGTGGGGATGGACAACT-3′; and vector-derived *mGFP*, 5′-AGCAGAGCTCGTTTAGTGAACC-3′ and 5′-GAAGCACTGGATGCCGTAGC-3′. Cycling conditions comprised initial denaturation at 95 °C for 4 min; 35 cycles of 95 °C for 30 s, 57 °C for 40 s, and 72 °C for 150 s; and final extension at 72 °C for 7 min. PCR products were separated on 1.75% Agarose E gel (#8100-100; Elisabeth Pharmacon) containing MIDORI Green Advance (#MG04; Elisabeth Pharmacon) in 1× borate buffer at 150 V for 30 min and visualized under UV illumination using an Azure C600 imaging system (Azure Biosystems).

For immunofluorescence verification of mGFP expression, representative SH-SY5Y and GIMEN populations were cultured on coverslips coated with Corning® Matrigel® hESC-Qualified Matrix (#354277; Corning), fixed with 3% paraformaldehyde for 20 min, permeabilized with 0.2% Triton X-100 in PBS for 3 min, and blocked with 3% BSA in PBS for 10 min. Cells were incubated with a goat polyclonal anti-GFP antibody (#ab6673; Abcam; 1:250) for 60 min at 37 °C, followed by donkey anti-goat IgG conjugated to Alexa Fluor 568 (#A-11057; Invitrogen, ThermoFisher Scientific; SH-SY5Y) or Alexa Fluor 647 (#A-21469; Invitrogen; GIMEN), both diluted 1:200, for 45 min at 37 °C. Nuclei were counterstained with Hoechst 33342 (1:1000 in PBS), and coverslips were mounted using ProLong™ Diamond Antifade Mountant (#P36961; Invitrogen). Images were acquired using an Axio Imager Z2 widefield fluorescence microscope and ZEN Blue software (Carl Zeiss Microscopy GmbH, Jena, Germany).

Stable populations were harvested for mRNA and protein isolation after 3 days in culture, and HTR3A transcript abundance and HTR3A and mGFP protein expression were assessed by qRT-PCR and western blotting, as described above. Downstream analyses were performed in three independent experiments using separately cultured passages of each established pooled population.

To assess the sensitivity of transduced stable pooled populations to the selective HTR3A receptor agonist, neuroblastoma cells were seeded in 96-well plates (#30096; SPL Life Sciences) at a density of 1000 cells per well in a defined DMEM/F12 based medium w/o FCS, as described above (see section Sphere-formation assay for details). After 24 h, cells were treated by the addition of fresh medium with N-methylquipazine dimaleate (NMQ; #0566; Tocris, Bristol, UK). The proliferation activity was analyzed after additional 6 days by MTT assay, as described above (see section Treatments and Cell viability assays for details).

### Statistical analysis

All the statistical analyses were performed with at least three independent biological replicates, as detailed in the figure legends, using GraphPad Prism 8.1.1 software (GraphPad Software, San Diego, CA, USA). In the bar graphs and violin plots, individual data points represent independent biological replicates (except for **Fig. 3f**, which includes technical replicates). For all violin plots, median and quartiles are shown. Bar graphs are presented as mean ± standard deviation (SD). Scatter dot plots used for group comparisons show the group mean, where individual data points refer to the mean value determined for individual cell lines in at least three independent biological replicates. Linear correlation between two datasets (**Supplementary Fig. 3b**) was tested by Pearson’s correlation coefficient (r). For correlation between *ASCL1/ERBB3* expression and patient age in large datasets (**Supplementary Fig. 3c**), the R2 Genomics Analysis and Visualization Platform (http://r2.amc.nl) was utilized. Violin plots showing the comparison of log2-transformed mRNA expression among 2 age groups, defined as <=18 (n = 414) and >18 months (n = 235) of age, respectively, were generated from a publicly available Kocak bulk transcriptomic dataset (GSE45547) comprising 649 annotated NB samples with ASCL1 and ERBB3 expression data. Statistical significance was determined by one-way ANOVA. For survival analyses (**Fig. 2a**, **Fig. 4b**), p-values were calculated from the plotted curves by performing the two-sided log-rank test. Statistical significance of the comparisons between two groups was determined by unpaired two-tailed Welch’s t-test (**Fig. 2e, f, Fig. 3b, f**, **Fig. 4c**, **Fig. 5b, e, f, Fig. 6b, d, f, g, Fig. 7d, e**). For comparisons between multiple groups for one variable, the one-way ANOVA test followed by post hoc Dunnett’s T3 (**Fig. 2c**, **Fig. 5d**, **Fig. 7a, c, Supplementary Fig. 5**) or Tukey’s (**Supplementary Fig. 1, 2**) multiple comparisons test was applied. p-values < 0.05 were considered statistically significant; *p < 0.05, **p < 0.01, ***p < 0.001, #p < 0.0001; ns refers to a p-value ≥ 0.05.

**Fig. 1.**
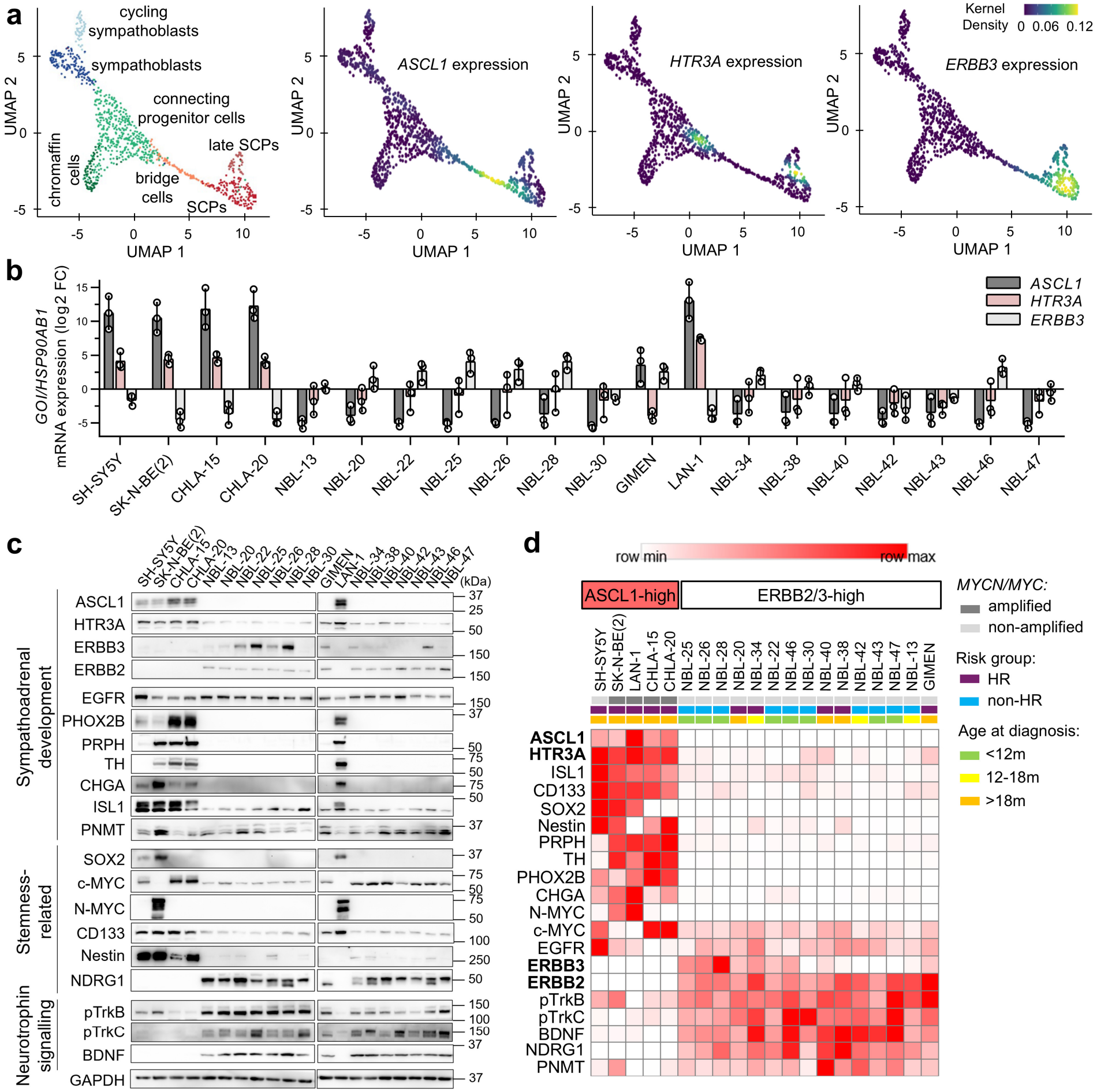
Markers of sympathoadrenal lineage development are mirrored in NB cell lines at protein level. **a,** Key pre-selected consensual markers of neural crest-adrenal medulla developmental pathway defined in scRNA-seq studies. UMAP embedding of adrenal medulla 8pcw dataset shows the expression of *ASCL1, HTR3A*, and *ERBB3*, corresponding to bridge/connecting progenitor cell phenotype and SCPs, respectively. Processed GSE163431 dataset visualized using a Shiny App [10]. **b**, Relative mRNA expression of candidate markers in a panel of 20 human NB cell lines analyzed by qRT-PCR. Data shown as mean ± SD plotted relative to mean marker value across the panel, biological n = 3, technical n = 3. **c,** Western blot profiling revealed heterogeneous ASCL1, HTR3A, and ERBB2/3 expression patterns across the NB cell line panel and pointed to coordinated protein expression with other sympathoadrenal development, stemness-related, and neurotrophin signaling markers. Blots are representative of three experiments. **d,** Heatmap summarizing protein expression of 20 markers across 20 NB cell lines. Hierarchical clustering (one minus Pearson correlation metric, average linkage) clearly separated ASCL1-high vs ERBB2/3-high protein signatures. Color range indicates relative mean expression calculated for each protein using densitometry values (biological n = 3; Supplementary Fig. 1, 2). Key clinicopathological characteristics are indicated.

**Fig. 2.**
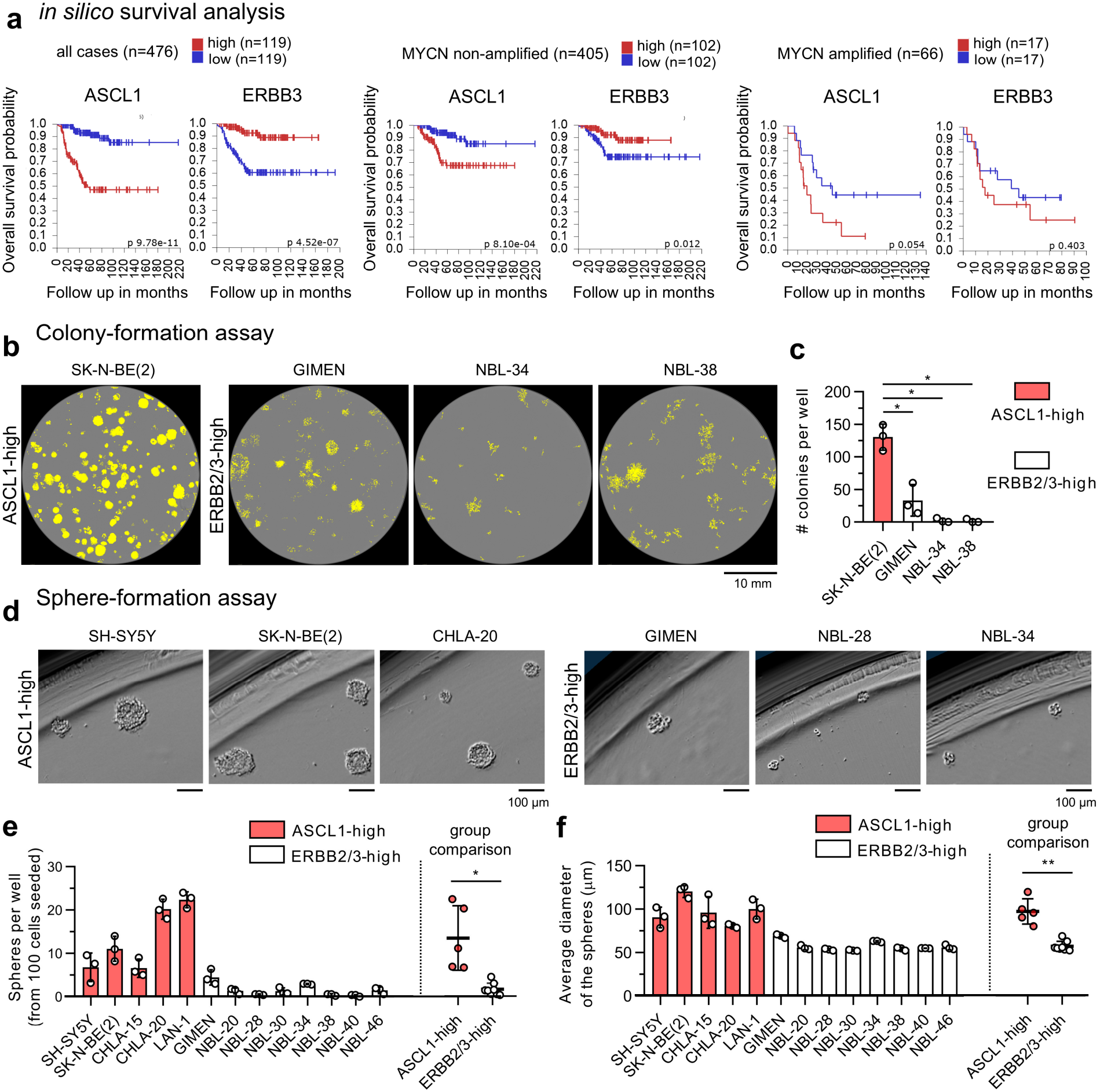
High levels of ASCL1 and HTR3A are associated with aggressive NB cell phenotypes. **a,** Survival analysis highlighted markedly different patient outcomes depending on the *ASCL1* vs. *ERBB3* expression (R2 platform, bulk RNA-seq, Kocak dataset, n = 476). Survival curves plotted for the top (high) and bottom (low) quartiles in different subcohorts; two-sided log-rank test. **b, c,** Colony-formation assay revealed significant differences in clonogenicity reflecting the differences in ASCL1 vs. ERBB3 expression. Representative whole-well images of colonies formed from 200 single cells after 14 days of cultivation (**b**). Confluence masks (yellow) were automatically generated by the IncuCyte® SX1 software; bar, 10 mm. Clonogenicity (**c**) was assessed as the number of colonies (>50 cells) quantified by automatic image analysis. Data presented as mean ± SD, biological n = 3, technical n = 3; *p < 0.05, **p < 0.01, one-way ANOVA followed by Dunnett’s T3 multiple comparisons test. **d-f,** Sphere-formation assay underscored the significant functional differences between ASCL1-high and ERBB2/3-high cell lines. Representative images of spheres formed by NB cells after 7 days of cultivation (**d**). Graph depicting the increased sphere formation capacity (**e**) and average sphere size (**f**) of five representative ASCL1-high cell lines compared with eight of their ERBB2/3-high counterparts 7 days after seeding. Data shown as mean ± SD, biological n = 3, technical n = 5; *p < 0.05, **p < 0.01, group comparison by unpaired two-tailed Welch’s t-test.

**Fig. 3.**
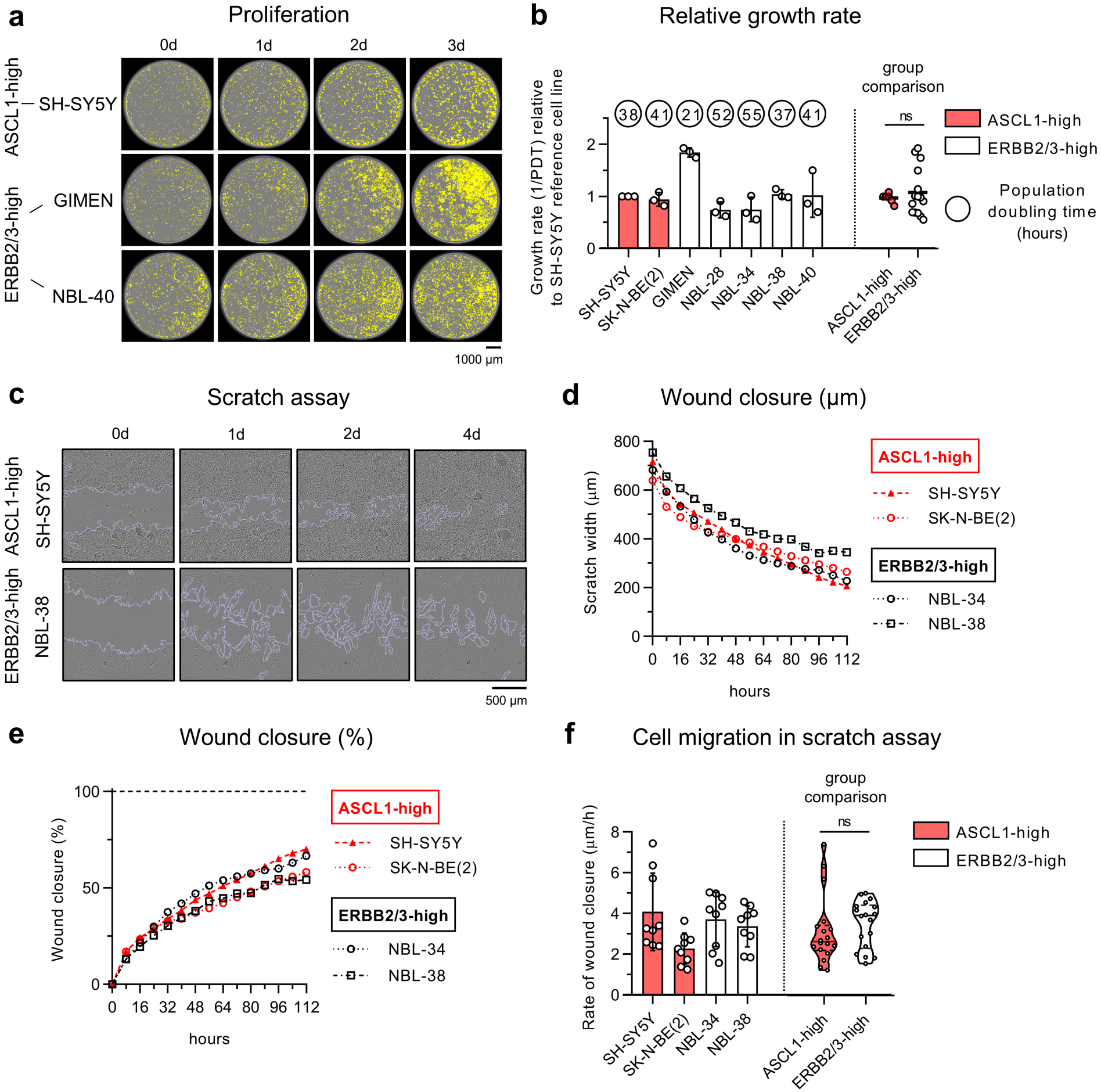
Enhanced self-renewal and stemness of ASCL1-high cells are not driven by increased proliferation or migration. **a, b,** Live-cell imaging growth rate analysis showed no significant differences in proliferation between ASCL1-high and ERBB2/3-high cell lines. Representative whole-well phase-contrast images at 0, 1, 2, and 3 days following the day after seeding (**a**). Confluence masks (yellow) were automatically generated by the IncuCyte® SX1 software. Population doubling times were calculated from cell confluence measurements in logarithmic phase of growth (**b**); data presented as mean proliferation rates ± SD, plotted relative to SH-SY5Y reference cell line; biological n = 3, technical n ≥ 8; ns – not significant, unpaired two-tailed Welch’s t-test. **c-f,** Cell migration analysis by *in vitro* scratch assay. Representative phase-contrast images of a cell monolayer at 0, 1, 2, and 4 days post-scratch (**c**), showing progressive closure of the denuded area (grey-outlined, automatically detected by the IncuCyte® SX1 software). Quantitative analysis of the scratch width over a 112-h period showing the distance migrated by cells from the wound edge toward the center (**d**), and quantification of wound closure percentage (**e**), corresponding to increasing confluence in the initial scratch area (t=0). Cell migration represented by the rate of wound closure over a 112-h period in µm/h (**f**), calculated by linear regression of wound width data. Data presented as mean ± SD; biological n = 3, technical n = 3 (all datapoints shown in **f**); ns – not significant, unpaired two-tailed Welch’s t-test.

**Fig. 4.**
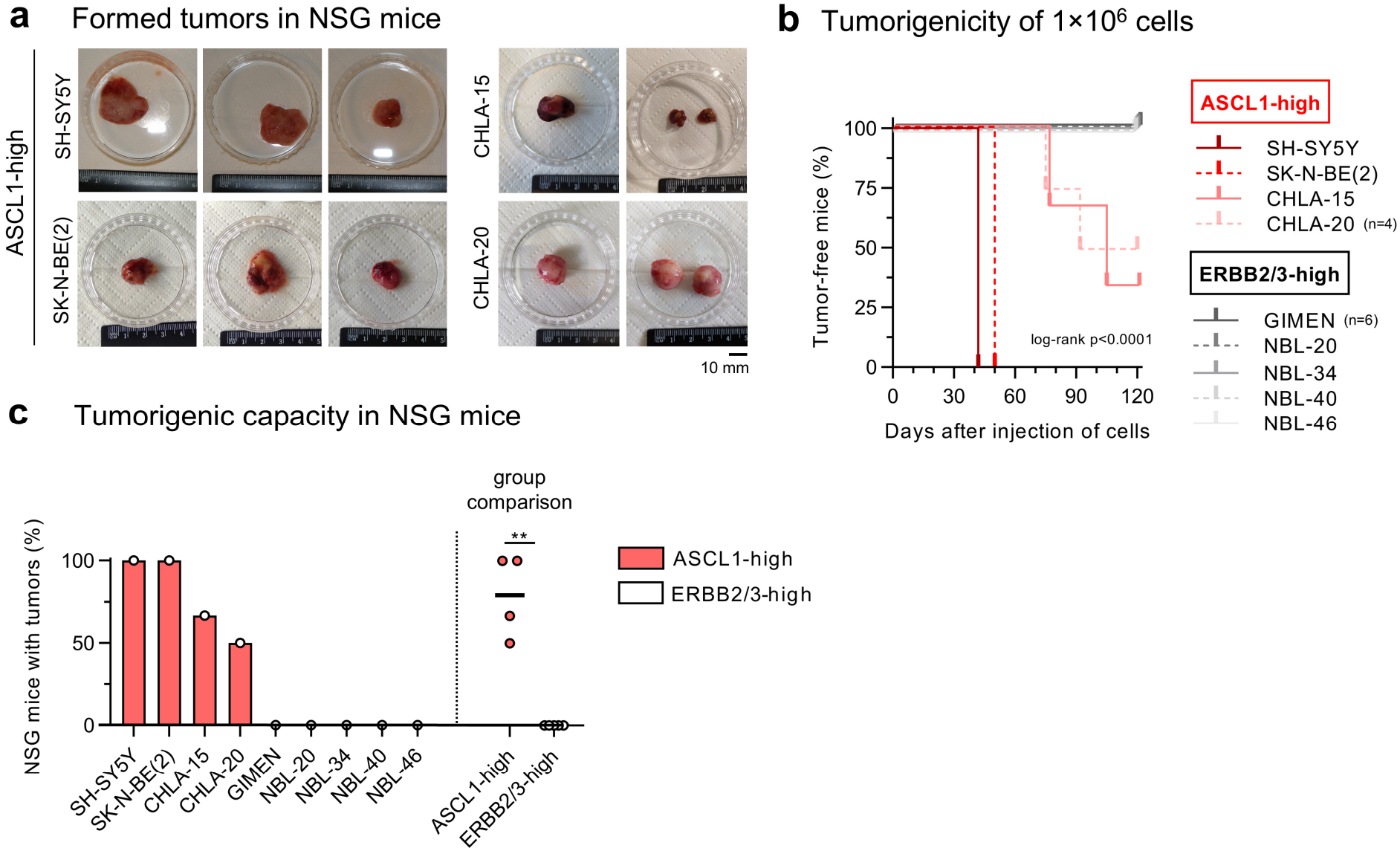
*In vivo* tumorigenicity assay validates enhanced aggressiveness and stem-like traits of ASCL1-high NB cells. ** a-c,** Tumorigenicity of four representative ASCL1-high and five representative ERBB2/3-high cell lines assessed in NOD/SCID gamma (NSG) mice (n = 3–6 mice per cell line). Xenograft tumors were formed exclusively by ASCL1-high cells (**a**), reaching the threshold size within 42–104 days after injection. Survival of xenograft model mice (**b**) reflects the tumor-initiating capacity and xenograft growth rates of 1×10^6^ cells of the NB cell lines tested. Endpoint data showing absolute tumor-forming efficiency (**c**) of ASCL1-high cell lines (10/13 mice in total) vs. ERBB2/3-high cell lines (0/18 mice in total); **p < 0.01, unpaired two-tailed Welch’s t-test.

**Fig. 5.**
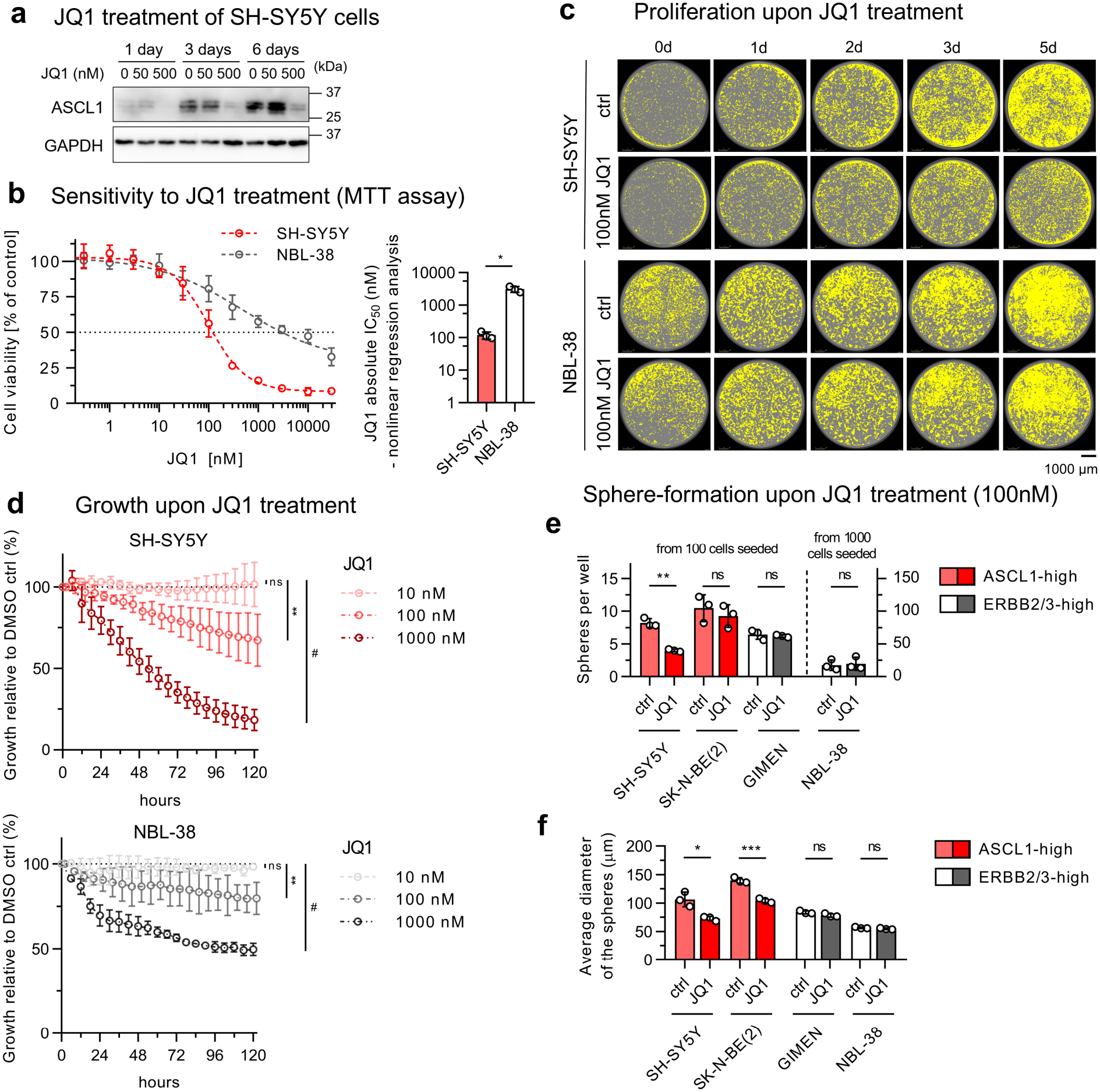
JQ1 elicits variable proliferative responses and selectively impairs sphere formation in ASCL1-high cells. **a,** Representative immunoblot demonstrating reduction of ASCL1 protein levels in SH-SY5Y cells following JQ1 treatment. **b,** JQ1 responses of ASCL1-high SH-SY5Y and ERBB2/3-high NBL-38 cells after 5 days, assessed by MTT. Left, dose–response curves normalized to untreated controls (mean ± SD). Right, absolute IC50 values (mean ± SD), biological n = 3, technical n = 5; *p < 0.05, unpaired two-tailed Welch’s t-test. **c,** Growth of SH-SY5Y and NBL-38 cells during 5-day treatment wuth 100 nM JQ1 treatment. Representative whole-well phase-contrast images are shown. Confluence masks (yellow) were automatically generated by the IncuCyte® SX1 software. Note the suppressed proliferation of SH-SY5Y cells. **d,** Live-cell imaging analysis of SH-SY5Y (top) and NBL-38 (bottom) cell growth during 5-day treatment with the indicated concentrations of JQ1. Growth was quantified based on changes in cell confluence over time relative to untreated controls. Data plotted as mean ± SD, biological n = 3, technical n = 5. Statistical significance at 120 h was determined by one-way ANOVA followed by Dunnett’s T3 multiple comparisons test, **p < 0.01, ***p < 0.001, #p < 0.0001, ns, not significant. **e-f,** Sphere-formation assay showing a more pronounced response to JQ1 in ASCL1-high than in ERBB2/3-high cell lines after 7 days of treatment. Graphs depicting the effects of 100nM JQ1 on sphere number (**e**) and average sphere size (**f**) in two representative cell lines of each group. Data shown as mean ± SD, biological n = 3, technical n = 5; *p < 0.05, **p < 0.01, ***p < 0.001, ns, not significant, unpaired two-tailed Welch’s t-test.

**Fig. 6.**
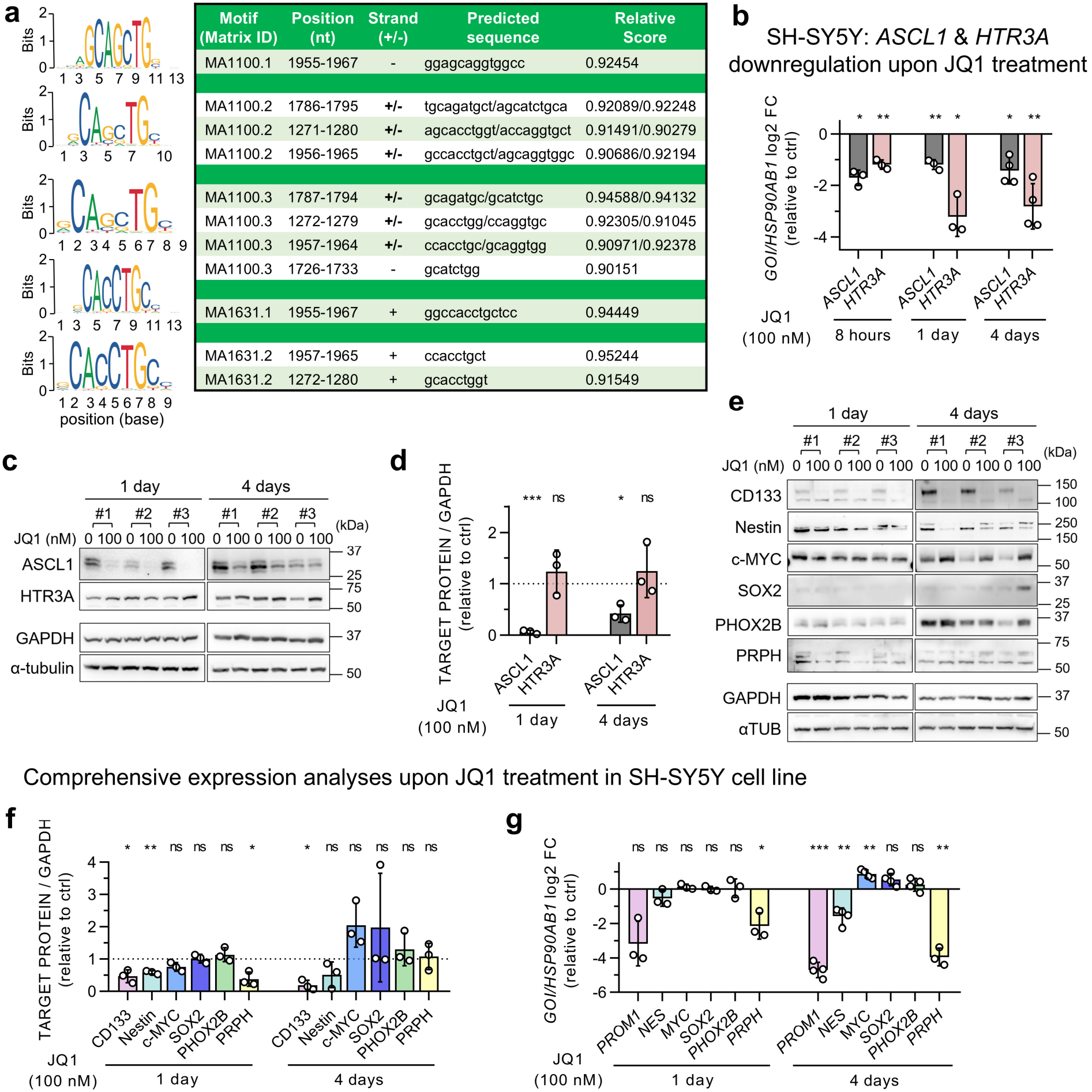
JQ1 treatment reveals a transcriptional link between ASCL1 and *HTR3A* in ASCL1-high NB cells. **a,** *In silico* analysis using JASPAR database shows 5 binding motifs with the top 11 hits of predicted high-confidence ASCL1 binding sites within the *HTR3A* promoter sequence. **b,** qRT-PCR analysis of the *ASCL1* and *HTR3A* expression in SH-SY5Y cells after JQ1 treatment. Normalized log2 FC values plotted as mean ± SD, relative to untreated controls, biological n = 3–4, technical n = 3. Note the significant *HTR3A* mRNA downregulation as early as 8 hours of treatment. **c, d,** Western blotting detection (**c**) followed by densitometric quantification (**d**) confirmed decreased ASCL1 expression in SH-SY5Y cells treated with 100 nM JQ1, yet with no significant effect on HTR3A protein levels. Plots show normalized protein expression relative to the respective untreated controls, mean ± SD, biological n = 3. **e, f,** Western blotting detection (**e**) and densitometric analysis (**f**) of proteins associated with stemness and adrenal medulla development upon JQ1 treatment in SH-SY5Y. Data presented as mean ± SD, relative to untreated controls, biological n = 3. **g,** qRT-PCR analysis of the normalized mRNA levels of selected markers, showing the effects of ASCL1 downregulation in SH-SY5Y. log2 FC values are shown as mean ± SD, relative to controls, biological n = 3–4, technical n = 3. Where applicable, statistical significance was assessed using an unpaired two-tailed Welch’s t-test, *p < 0.05, **p < 0.01, ***p < 0.001, ns, not significant.

**Fig. 7.**
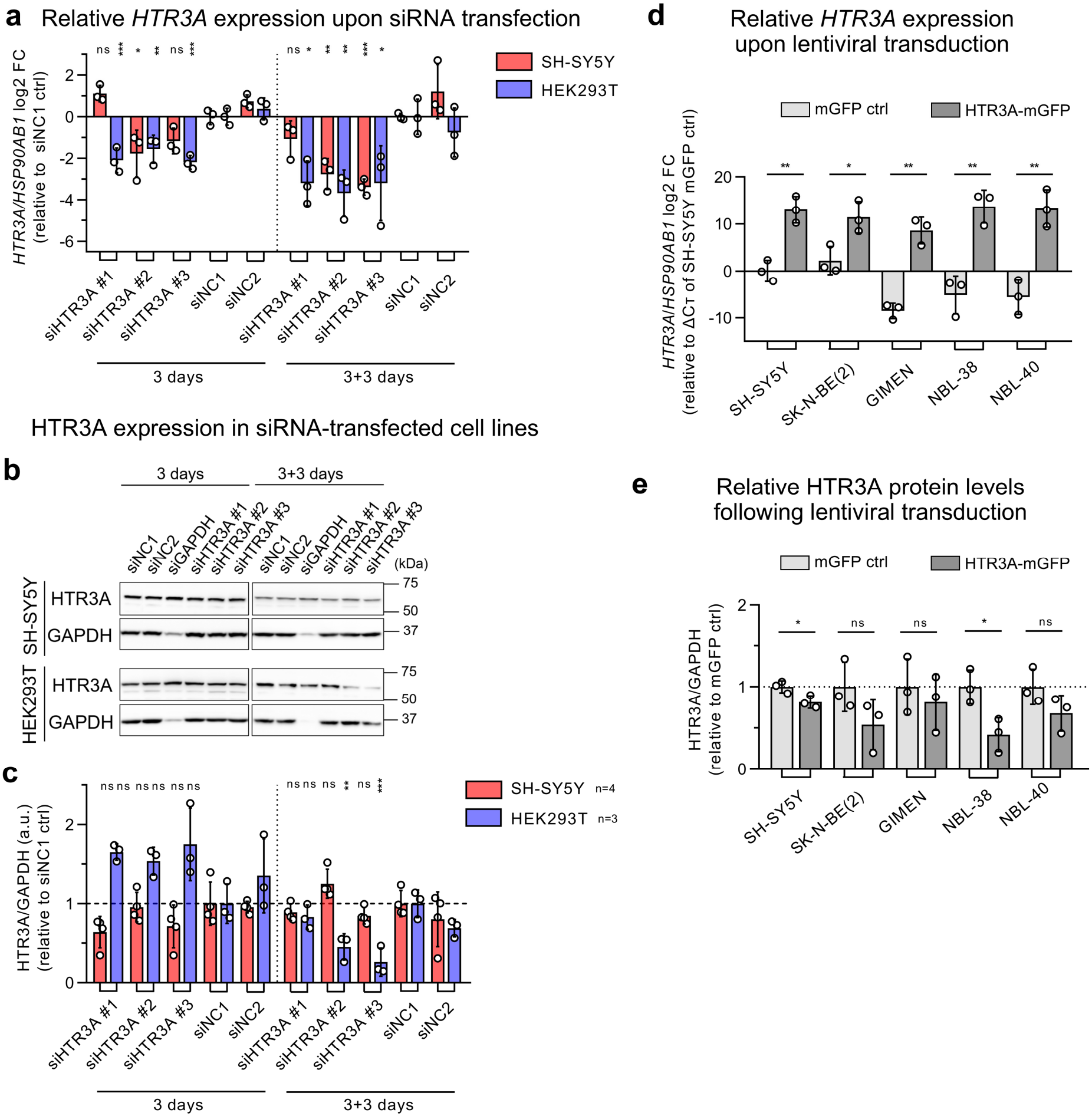
Genetic manipulation corroborates the HTR3A mRNA–protein discrepancy observed after JQ1 treatment. **a**, qRT-PCR analysis of *HTR3A* expression following RNA interference in SH-SY5Y and non-neuroblastoma HEK293T control cells. Normalized log2 FC values plotted as mean ± SD, relative to siNC1 controls, biological n = 3, technical n = 3. Statistically significance vs. siNC1 was determined by one-way ANOVA followed by Dunnett’s T3 multiple comparisons test, *p < 0.05, **p < 0.01, ***p < 0.001, ns, not significant. **b, c,** Western blotting detection (**b**) followed by densitometric quantification (**c**) confirmed decreased HTR3A protein levels only in HEK293T cells 6 days after siRNA transfection, yet with no significant effect observed in SH-SY5Y cells. Blots (**b**) are representative of three experiments. Protein levels normalized to GAPDH (**c**) are plotted relative to the respective siNC1 controls as the mean ± SD, biological n = 3 (HEK293T) and n = 4 (SH-SY5Y), respectively; **p < 0.01, ***p < 0.001, ns, not significant, one-way ANOVA followed by Dunnett’s T3 multiple comparisons test. **d**, qRT-PCR analysis of *HTR3A* expression following lentiviral transduction in 5 NB cell lines, showing >1000-fold upregulation. Normalized log2 FC values are shown as mean ± SD relative to SH-SY5Y mGFP ctrl, biological n = 3, technical n = 3; *p < 0.05, **p < 0.01, unpaired two-tailed Welch’s t-test. **e,** Western blotting analysis of HTR3A protein expression following lentiviral transduction in 5 NB cell lines. Densitometric values were normalized to GAPDH and SUM density and plotted relative to the respective mGFP controls (mean ± SD, biological n = 3); *p < 0.05, ns, not significant, unpaired two-tailed Welch’s t-test.

## RESULTS

### scRNA-seq-defined sympathoadrenal developmental signatures are recapitulated at the protein level across heterogeneous NB cell lines

Despite recent advances in defining consensual markers of sympathoadrenal developmental states by scRNA-seq [8,11,12,31,32], the corresponding protein expression patterns, crucial for potential implementation as cost-effective NB biomarkers, remain unclear. We first asked whether pre-selected markers corresponding to SCPs and bridge/connecting progenitor states are expressed heterogeneously across established and patient-derived NB cell lines, potentially reflecting clinically relevant differences. Primarily, we focused on three markers of key adrenal medulla developmental states (**Fig. 1a**): (i) ASCL1, a canonical bridge cell marker and driver transcription factor underlying the sympathoadrenal fate specification, (ii) serotonin receptor subunit HTR3A, expressed in bridge/connecting progenitor cells and associated with an early sympathoblast lineage bias [10], and (iii) RTK-family receptor ERBB3, acting together with its co-receptor ERBB2, canonical markers of the SCP transcriptional program associated with favorable NB prognosis [33].

Initial qRT-PCR analysis across a panel of 20 human NB cell lines revealed substantial variability in the mRNA levels of the selected markers, with *ERBB3* generally following the opposite trend than *ASCL1* and *HTR3A* (**Fig. 1b**). Importantly, marked differences in ASCL1, HTR3A, ERBB3, and ERBB2 expression across the NB panel were validated at the protein level (**Fig. 1c, Supplementary Fig. 1a-d**). To extend this analysis and better characterize heterogeneous molecular signatures in NB, we probed for additional protein markers associated with adrenal medulla development (i.e., EGFR, PHOX2B, PRPH, TH, CHGA, ISL1, PNMT), stemness (SOX2, c-MYC, N-MYC, CD133, nestin, NDRG1) and neurotrophin signaling (pTRKB, pTRKC, BDNF). This expanded panel of 20 markers (**Fig. 1c, Supplementary Fig. 1, 2**) revealed significant, coordinated variation in the expression of several key proteins, segregating the studied cell lines into two distinct groups (**Fig. 1d, Supplementary Fig. 3a**): (i) ASCL1-high co-expressing HTR3A, PHOX2B, PRPH, CHGA, CD133, c-MYC/N-MYC, resembling signatures of bridge cells and more differentiated sympathoblasts and chromaffin cells; and (ii) ERBB2/3-high group characterized by elevated levels of BDNF, pTrkB, pTrkC and NDRG1, markers typically associated with SCPs in the developing adrenal medulla.

Together, these coordinated protein profiles delineated two distinct developmentally aligned NB phenotypes that also differed in their clinical associations. Namely, high expression of ERBB2/3 was predominantly detected in cell lines derived from non-HR NB and from younger patients, while the group characterized by high levels of ASCL1 and HTR3A consisted solely of cell lines derived from older, HR NB patients (**Fig. 1d, Supplementary Fig. 1a-d**, **Supplementary Fig. 3b**). In line with these findings, reverse validation using the *in silico* analysis of independent transcriptomic datasets confirmed the association between high *ASCL1 vs ERBB3* expression and older *vs* younger patient age (**Supplementary Fig. 3c**).

Correlation analysis across NB cell lines further suggested the presence of coordinated protein expression modules, revealing interconnected relationships among the investigated developmental, neuronal and stemness-associated markers (**Supplementary Fig. 3d**), including a strong positive correlation of ASCL1/HTR3A signature with CD133 and c-MYC/N-MYC expression, and confirming their negative correlation with ERBB2/3 (**Supplementary Fig. 3b, d**).

Importantly, the unveiled protein expression patterns closely correspond with mRNA levels, as confirmed by complementary qRT-PCR analysis with 12 representative markers included (**Supplementary Fig. 3e**). These findings demonstrate that developmentally guided scRNA-seq data are relevant in NB at protein level and identified two distinct protein expression signatures, prompting us to further investigate their biological basis and clinical relevance.

### High ASCL1 and HTR3A expression pattern identifies NB with aggressive traits and poor prognosis

Given the enrichment of stemness-associated markers in the ASCL1-high group, we next asked whether the opposing expression signatures correspond to patient survival and aggressive NB phenotypes. To address this question, we analyzed publicly available transcriptomic datasets. Consistent with previous reports [34], high *ASCL1* expression denotes significantly poorer prognosis across *MYCN*-amplified and -non-amplified NB tumors (**Fig. 2a**). In contrast, high *ERBB3* expression correlates with favorable outcomes and is significantly associated with better overall survival in *MYCN*-non-amplified cases (**Fig. 2a**). The identified opposing prognostic implications of *ASCL1* and *ERBB3* expression further supported the rationale to interrogate potential biological differences between the two NB expression signatures.

To determine whether these expression phenotypes are reflected in distinct cellular behaviors, we performed a series of functional assays evaluating aggressiveness and stem-like traits in ASCL1-high and ERBB2/3-high NB cells. Colony-formation assay revealed significantly higher clonogenic potential of ASCL1-high SK-N-BE(2) cells compared with their ERBB2/3-high counterparts (**Fig. 2b, c**). More importantly, high ASCL1 and HTR3A expression was associated with enhanced sphere-forming capacity, as reflected by both increased sphere size and a higher frequency of sphere-forming cells across 13 representative NB cell lines (**Fig. 2d-f**).

Notably, comparable proliferation rates among ASCL1-high and ERBB2/3-high cell lines indicate that the enhanced clonogenic and sphere-forming capacities primarily reflect differences in stem-like properties rather than proliferative activity (**Fig. 3a, b**). While ASCL1-high cells showed enhanced stem-like traits *in vitro*, their migratory potential did not differ from that of their ERBB2/3-high counterparts, as assessed by an *in vitro* scratch assay (**Fig. 3c-f**). Collectively, these results suggest that the bridge/connecting progenitor cell-like expression phenotype translates into higher aggressiveness and stem-like traits *in vitro*, yet not into increased migration or proliferation of NB cells. Accordingly, we next examined whether these protein signatures were also associated with *in vivo* tumorigenicity, considered one of the most comprehensive functional assays of cancer stemness [35]. Indeed, the ASCL1-high NB cell lines showed pronounced tumor-initiating capacity in immunodeficient NOD/SCID gamma (NSG) mice, with all tested cell lines forming xenograft tumors (4/4), whereas none of their ERBB2/3-high counterparts formed tumors (0/5), even after 4 months following injection (**Fig. 4**).

### Pharmacological perturbation reveals ASCL1-high signature-specific NB responses

To gain mechanistic insight into the aggressive, stem-like phenotype associated with the ASCL1-high signature, we used the potent BET bromodomain inhibitor JQ1 as a tool compound to suppress ASCL1 expression (**Fig. 5a**). By competitively binding the acetyl-lysine recognition pocket of BRD4, JQ1 displaces this epigenetic reader from acetylated histones (i.e. H3K27Ac) at enhancer and promoter regions, thereby preventing the recruitment of transcriptional machinery (including RNA polymerase II and co-activators like p-TEFb) to target regulatory elements such as the *ASCL1* enhancer [36].

To initially assess JQ1 responsiveness, we compared ASCL1-high SH-SY5Y and ERBB2/3-high NBL-38 cells in a five-day MTT assay. SH-SY5Y cells showed greater sensitivity to JQ1, with reduced metabolic activity at lower concentrations than NBL-38 cells (**Fig. 5b**). In line with these findings, detailed live-cell growth analysis further demonstrated a gradual, dose-dependent growth suppression in both cell lines, with a more pronounced effect in SH-SY5Y cells (**Fig 5c, d**). To further assess the functional response, we examined sphere formation in two representatives of each expression phenotype. At 100 nM JQ1, sphere formation was selectively impaired in ASCL1-high cells, with reduced sphere number and size in SH-SY5Y and reduced sphere size in SK-N-BE(2), whereas neither parameter was significantly altered in their ERBB2/3-high counterparts, GIMEN and NBL-38 cells (**Fig. 5e, f**).

Because GIMEN cells showed no significant sphere-forming response, we additionally examined their metabolic response to JQ1. Notably, GIMEN cells exhibited IC50 value comparable to that of ASCL1-high SH-SY5Y cells, both close to 100 nM (**Supplementary Fig. 4**), despite their higher basal proliferation rate (**Fig. 3b**), which may have contributed to the endpoint MTT response. Such cell-line-specific differences may reflect broader dependence on BRD4-mediated transcriptional regulation beyond ASCL1 alone, consistent with its role in maintaining NB core regulatory circuitry [34,37,38]. Thus, although metabolic and growth responses did not consistently segregate with the two expression phenotypes, the preferential impairment of sphere formation was observed specifically in ASCL1-high cells across both tested lines (**Fig. 5e, f**). This is consistent with our descriptive data linking this expression signature to stem-like properties rather than increased proliferation (**Fig. 2, 3**). We therefore decided to explore potential underlying molecular mechanisms, examining whether the JQ1-mediated perturbation extends to other components of the coordinated ASCL1-high expression program.

### ASCL1 expression is tightly linked with *HTR3A* transcriptional regulation

Given its developmental relevance together with its close association with ASCL1 across our NB cell line panel, we next asked whether *HTR3A* could represent a previously unrecognized transcriptional target of ASCL1. In principle, as a master transcription factor, ASCL1 might contribute to *HTR3A* transcription either directly by binding to the promoter or indirectly through broader changes in cellular identity. As a basic helix-loop-helix (bHLH) transcription factor, ASCL1 canonically binds E-box motifs (5′-CANNTG-3′), strongly preferring the 5′-CAGCTG-3′ sequence [39]. To address potential direct binding, we first performed an *in silico* analysis of the *HTR3A* promoter using the JASPAR database of manually curated transcription factor binding profiles. We identified multiple high-scoring putative ASCL1 binding sites within the *HTR3A* promoter region (**Fig. 6a**). Notably, some of the positions reported by the software can be bound by ASCL1 on both the (+) and (-) DNA strands, further emphasizing their biological potential. Thus, we used JQ1-mediated suppression of ASCL1 to assess this predicted regulation of *HTR3A* expression by disrupting enhancer-driven transcriptional activation.

As expected, JQ1 treatment reduced ASCL1 expression at both the mRNA (**Fig. 6b**) and protein (**Fig. 6c, d**) levels, although partial recovery of protein expression was observed following prolonged 4-day exposure (**Fig. 6c, d**). Importantly, suppression of ASCL1 was accompanied by a rapid decrease in *HTR3A* mRNA levels, detectable as early as 8 hours after JQ1 treatment (**Fig. 6b**), providing mechanistical support for transcriptional regulation of *HTR3A* by ASCL1. In contrast, HTR3A protein abundance remained unchanged across all analyzed time points (**Fig. 6c, d**), raising the possibility that changes in HTR3A transcript levels are not directly reflected at the protein level. Further analyses revealed broader expression changes associated with suppression of ASCL1-high signature following 1-day and 4-day JQ1 treatment in SH-SY5Y cells, including marked downregulation of CD133 (*PROM1*), nestin (*NES*), and PRPH at both mRNA and protein levels (**Fig. 6e–g**). In contrast, c-MYC, SOX2, and PHOX2B protein levels remained largely unaffected (**Fig. 6e–g**). Overall, these findings suggest that ASCL1 inhibition may contribute to broader remodeling of the ASCL1-high NB transcriptional program.

The striking discrepancy between HTR3A transcript and protein levels observed after JQ1 treatment led us to investigate the regulation of HTR3A expression using genetic approaches. First, we employed RNA interference to reduce HTR3A expression in the ASCL1-high (HTR3A-high) NB cell line SH-SY5Y. Although two out of three target-specific siRNAs (#2 and #3) significantly reduced *HTR3A* mRNA levels after 6 days following transfection (**Fig. 7a**), no corresponding reduction in HTR3A protein abundance was detected in SH-SY5Y cells (**Fig. 7b, c**). However, in HEK293T control cells, prolonged HTR3A silencing substantially reduced protein abundance (**Fig. 7b, c**), and the RNA interference efficiency was also validated in both cell lines by positive control siRNA targeting GAPDH (**Fig. 7b, Supplementary Fig. 5**). These results indicate that despite markedly downregulated HTR3A transcripts, corresponding protein levels are more readily modulated in non-NB cellular context.

We next pursued the opposite approach by ectopically overexpressing HTR3A via lentiviral transduction in five NB cell lines, comprising models with low and high endogenous HTR3A expression (ERBB2/3-high and ASCL1-high, respectively). Successful genomic integration of the mGFP-tagged HTR3A transgene in stable pooled populations was confirmed by endpoint PCR (**Supplementary Fig. 6a**), yet the protein expression detected by anti-GFP immunofluorescence and immunoblotting was significantly lower than that of cells transduced with the mGFP control construct (**Supplementary Fig. 6b-c**). Conversely, despite markedly elevated *HTR3A* mRNA levels (**Fig. 7d**), no corresponding increase in HTR3A protein abundance was detected by western blotting (**Fig. 7e**, **Supplementary Fig. 6c**). Consistent with these findings, HTR3A-mGFP-transduced cells did not show changes in their response to HTR3A agonist NMQ (**Supplementary Fig. 6d**), supporting the immunoblotting results and suggesting that, although successful, transduction with the HTR3A expression construct did not result in a biologically relevant increase in HTR3A activity in NB cells. Together, our findings from multiple complementary approaches consistently demonstrate that substantial perturbations in HTR3A transcript levels are not accompanied by changes in HTR3A protein abundance. This indicates a remarkably tight post-transcriptional regulation of HTR3A in NB cells, warranting further investigation of HTR3A protein expression as a potential NB biomarker that may more faithfully reflect cellular phenotype than transcript-level measurements alone.

## DISCUSSION

The striking clinical heterogeneity of NB is increasingly viewed in the context of its developmental diversity. Single-cell studies have identified multiple sympathoadrenal states, further highlighting substantial inter- and intratumoral heterogeneity in NB [8,10–12,21]. This developmental framework may help explain why tumors with apparently similar genetic backgrounds can exhibit markedly different biological phenotypes and clinical behavior [8,17]. Markers associated with transient developmental states provide an attractive entry point for resolving biologically distinct NB identities. ASCL1 is a key regulator of sympathoadrenal differentiation, whereas HTR3A expression, originally described as a canonical bridge cell marker in mice, spans transitional sympathoadrenal populations in humans and overlaps substantially with early sympathoblast programs [10,11,40]. HTR3A should therefore be regarded as a component of a broader transitional program rather than as a one-to-one surrogate for a specific cell type [9–11]. Nevertheless, its developmental association may remain functionally relevant: a serotonin/HTR3A-dependent negative feedback loop limits bridge-cell proliferation during adrenal development, while HTR3A-high NB cells similarly respond to excessive receptor stimulation with reduced proliferation [16].

Although developmental expression programs have been linked to clinically distinct NB states at the transcriptomic level [8,10], their translation into coordinated protein expression signatures remains largely unexplored. We address this gap through systematic protein-level profiling, linking developmental identities to candidate NB markers with potential translational utility. Our profiling across an extensive NB cell line panel showed that these markers were heterogeneously, yet interdependently expressed, forming two non-overlapping states: an ASCL1-high signature with high HTR3A protein abundance and an opposing ERBB2/3-high signature associated with low HTR3A expression. While these coordinated protein states resemble transcriptomic signatures of sympathoadrenal development, they should not be viewed as direct counterparts of specific developmental populations or a particular cell of origin, but rather as biologically informative, developmentally contextualized NB phenotypes.

Importantly, the ASCL1-high signature was associated with enhanced stem-like and tumorigenic properties, indicating selective enrichment of traits linked with aggressive disease. Indeed, the two signatures were associated with patient age, risk group, and outcome: high ASCL1 expression predicted poor prognosis, whereas ERBB3 showed opposing clinical associations. Thus, our study demonstrates that developmental identities defined by scRNA-seq can be reflected in functionally and clinically distinct protein-level phenotypes in NB.

The developmental functions of ERBB3 and ERBB2 provide a possible link between the identified ERBB2/3-high signature and an SCP-associated phenotype. ERBB3, activated by NRG1, is a key component of signaling that supports SCP maintenance, migration, and adrenal colonization [41–44], providing a developmental context for the SCP-like features of the ERBB2/3-high phenotype. Consistent with this association, Schwannian stroma and SCP-like, SOX10-positive populations have long been associated with more favorable NB biology [10,11,21,25]. However, Schwannian stroma does not imply an SCP origin of tumor cells or establish equivalence between stromal SCP-like cells and the ERBB2/3-high tumor-cell phenotype. Rather, our findings suggest that the favorable biology associated with SCP-like programs may be relevant to the ERBB2/3-high phenotype, while remaining distinct from the contribution of Schwannian elements in the tumor microenvironment.

Consistent with its established role in adrenergic core regulatory circuitry and association with aggressive NB biology [34,45], our findings place ASCL1 within a coordinated protein-level module closely associated with HTR3A and distinct from the ERBB2/3-high phenotype. Rather than serving merely as a prognostic marker, ASCL1 may represent a regulatory node linking cellular identity to phenotype. Whether this state constitutes a therapeutically actionable dependency remains to be established.

To explore this possibility, we used JQ1 to suppress BET-dependent transcription and consequently ASCL1 expression. While growth-related responses did not uniformly segregate with expression phenotype, sphere formation was preferentially impaired in the tested ASCL1-high models, accompanied by consistent suppression of ASCL1 mRNA and protein levels in SH-SY5Y cells. Given the broader transcriptional effects of BET inhibition in NB [38], JQ1 served primarily as a tool for perturbing the ASCL1-associated regulatory state rather than as a selective ASCL1 inhibitor. Notably, ASCL1 suppression was accompanied by a rapid reduction in *HTR3A* transcripts and pronounced downregulation of CD133, nestin, and PRPH, consistent with partial remodeling of a broader ASCL1-dependent transcriptional program.

Importantly, the functional link between ASCL1 and *HTR3A* is supported by previous observations showing *HTR3A* upregulation following ASCL1-induced fibroblast reprogramming [46] and coordinated *HTR3A* and *ASCL1* downregulation following *LMO1* or *MYCN* knockdown [34]. Such coordination is biologically plausible given the established role of ASCL1 in controlling lineage-specific transcriptional programs, including direct regulation of *PROM1* (CD133) in neuroendocrine cancer cells [47]. By contrast, c-MYC levels showed only modest fluctuations, with no consistent decrease, suggesting that this transcriptional remodeling was not primarily mediated by changes in c-MYC expression (Fig. 6e-g). This selective response parallels findings in SCLC, where JQ1 suppressed ASCL1 without reducing c-MYC levels [48], and is consistent with broader evidence that *MYC* dependence on BET-mediated transcription is highly context dependent [49,50].

Whether this transcriptional control of *HTR3A* is direct or reflects broader BET-dependent or secondary effects remains an important question for future studies. A particularly unexpected finding was the pronounced uncoupling between HTR3A transcript and protein abundance. Although HTR3A protein has been successfully manipulated in other cell types [51,52], including our experiments in human embryonic kidney HEK293T cells, our mechanistic studies in NB cells show that reduced transcript levels following either JQ1 treatment or RNA interference did not result in HTR3A protein loss even after several days. The fact that HTR3A depletion was readily detectable in HEK293T cells, together with validation of RNA interference efficiency at protein levels using a positive-control siRNA in NB cells, further suggests that this post-transcriptional buffering of HTR3A protein levels is context-dependent.

Together with the results of lentivirus-mediated HTR3A overexpression, these complementary approaches supported the apparent stability of the HTR3A protein despite sustained changes in transcript levels. Notably, lentiviral HTR3A overexpression also did not alter NMQ sensitivity, providing functional support for the lack of a biologically relevant increase in receptor abundance. Interestingly, such consistent uncoupling between mRNA and protein levels is biologically plausible, as HTR3A forms subunits of a pentameric ligand-gated ion channel whose ER-dependent assembly and surface expression are regulated by accessory chaperones such as RIC-3 and by post-translational trafficking mechanisms [53,54]. Moreover, prolonged changes in 5-HT3 receptor availability can occur without detectable receptor internalization or changes in surface receptor abundance [55]. While adrenergic NB cells exhibit a lineage-selective dependency on ASCL1 [34,45,56], the limited impact of transcript-level perturbations on HTR3A protein abundance precluded direct assessment of its functional contribution to the ASCL1-high phenotype. Observed HTR3A protein stability instead points to tight homeostatic control that may maintain receptor abundance within a functionally constrained range despite large changes in *HTR3A* transcript levels. Whether some of these mechanisms underlie the relative stability of HTR3A in NB cells remains an important question for future studies.

NB plasticity is prominently illustrated by bidirectional transitions between adrenergic (ADRN) and mesenchymal (MES) identities governed by distinct core regulatory circuitries [20,57,58]. These transitions can be experimentally induced, e.g., by perturbing lineage-defining transcription factors or NOTCH signaling, and may also be shaped by extrinsic cues such as growth factors, inflammatory signals, or therapeutic pressure [18,59]. ADRN identity involves ASCL1, PHOX2A/B, and HAND2, whereas MES identity has been associated with PRRX1, SOX9, SNAI2, and extracellular-matrix programs, with transitional states also described in primary tumors [34,59,60]. To this extent, identified ASCL1-high and ERBB2/3-high protein signatures may intersect with the established ADRN–MES axis while providing complementary insights into NB heterogeneity. The ASCL1-high phenotype shows clear ADRN-associated features, whereas the extent to which the SCP-associated ERBB2/3-high phenotype overlaps with MES identity remains unresolved. Although JQ1 reduced ASCL1 and partially remodeled the associated expression program, our data provide no evidence of a transition toward the ERBB2/3-high state. Future studies may clarify whether these signatures represent stable or interconvertible phenotypic states and identify the factors governing any transitions between them.

Finally, although the present study provides a framework for understanding developmentally linked protein signatures in NB, several limitations should be acknowledged. NB cell lines preserve substantial cellular heterogeneity, as documented by scRNA-seq studies that identified distinct populations resembling several sympathoadrenal states within individual established cell lines [10]. Cell lines may undergo selection and adaptation during long-term culture, and therefore may not fully recapitulate characteristics of respective primary tumors [10,58,61,62]. The signatures observed across our panel may therefore represent dominant or composite phenotypes rather than uniform states, and their representation at the single-cell level and within primary tumors requires validation. Nevertheless, our findings identify protein-level developmentally informed signatures that provide a complementary framework for characterizing phenotypic heterogeneity in neuroblastoma.

## CONCLUSION

Overall, our study links developmental cell states resolved by single-cell transcriptomics to protein-level heterogeneity in NB and identifies opposing ASCL1/HTR3A and ERBB2/3 signatures associated with distinct clinical and biological phenotypes. The association of the ASCL1-high state with unfavorable clinical features, enhanced sphere-forming capacity, and in vivo tumorigenicity underscores its biological and potential therapeutic relevance, supported by the preferential sensitivity to BET inhibition. While ASCL1 suppression downregulated HTR3A transcripts, HTR3A protein abundance remained resistant to multiple perturbations, suggesting a previously unrecognized post-transcriptional buffering of HTR3A protein levels in NB cells. Together, these findings nominate ASCL1 and HTR3A as candidate biomarkers and provide a framework to further dissect NB heterogeneity. Immunohistochemical validation in clinically annotated primary NB cohorts is warranted to evaluate whether these markers can improve risk stratification beyond established clinical and molecular factors.

## LIST OF ABBREVIATIONS

ADRN: adrenergic
ASCL1: achaete-scute family
bHLH transcription factor 1
ERBB2: erb-b2 receptor tyrosine kinase 2
ERBB3: erb-b2 receptor tyrosine kinase 3
HR: high risk
HTR3A: 5-hydroxytryptamine receptor 3A
MES: mesenchymal
NB: neuroblastoma
non-HR: non-high risk, low or intermediate risk
NSG: NOD/SCID gamma
SCPs: Schwann cell precursors
scRNA-seq: single-cell transcriptomics

## DECLARATIONS

### Ethics approval and consent to participate

The study was conducted according to the guidelines of the Declaration of Helsinki, and approved by the Ethics Committee of St. Anne’s University Hospital, Brno, Czech Republic (ref. no.: EK-FNUSA-20/2023, granted on June 21, 2023). All noncommercial patient-derived cell lines were obtained with written informed consent permitting secondary research use and were originally established under research projects (IGA MZCR NR/9125-4, AZV MZCR 15-34621A, and MU 0829/2018) approved by Masaryk University’s research ethics bodies (ref no. 23/2005, 26/08/2014, and EKV-2018-075, respectively). The animal experiments were approved by the Institutional Animal Care and Use Committee of the Masaryk University and registered by the Ministry of Education, Youth and Sports of the Czech Republic (ref. no. MSMT-4408/2016-6 and MSMT-41139/2020-3) as required by national legislation.

### Consent for publication

Written informed consent for publication of the clinical data was obtained from all patients or their legal guardians.

### Availability of data and materials

All data generated or analyzed during this study are included in this published article and its supplementary information files. Analyzed public datasets are available in online repositories using accession numbers detailed in the article.

### Authors’ contributions

L.S., J.Sk., and J.N. jointly conceived the main idea of this study and designed the experiments. L.S. conducted key experiments and acquired most of the data in NB cell lines. J.N., L.S., and J.Sk. carried out the *in vivo* tumorigenicity assays. B.S. performed the colony-formation assay and assessed cell migration and doubling time. R.V., J.St., and K.P. provided patient-derived NB cell lines annotated with relevant clinicopathological data. J.Sk. secured funding and supervised the study. L.S. performed all data and statistical analyses, conceptualized and drafted the manuscript. J.Sk. and J.N. contributed to data interpretation and revised the manuscript. All authors read and approved the final manuscript.

## Acknowledgements

J.Sk. and L.S. were supported by the Ministry of Health of the Czech Republic in cooperation with the Czech Health Research Council within the National Institute for Cancer Research, project No. NW26A-NUVR. The authors thank Dr. Jan Verner, Dr. Karolína Bořánková, Johana Marešová, and Dagmar Štodtová for their skillful technical assistance. We also thank Prof. Lumír Krejčí (Department of Biology, Faculty of Medicine, Masaryk University, Brno, Czech Republic) for providing the GIMEN and LAN-1 NB cell lines, and Dr. Michal Šmída (Centre for Molecular Medicine, Central European Institute of Technology, Masaryk University, Brno, Czech Republic) for providing the HEK293T cell line.

## SUPPLEMENTARY MATERIAL

### SUPPLEMENTARY FIGURES

**Supplementary Fig. 1.**
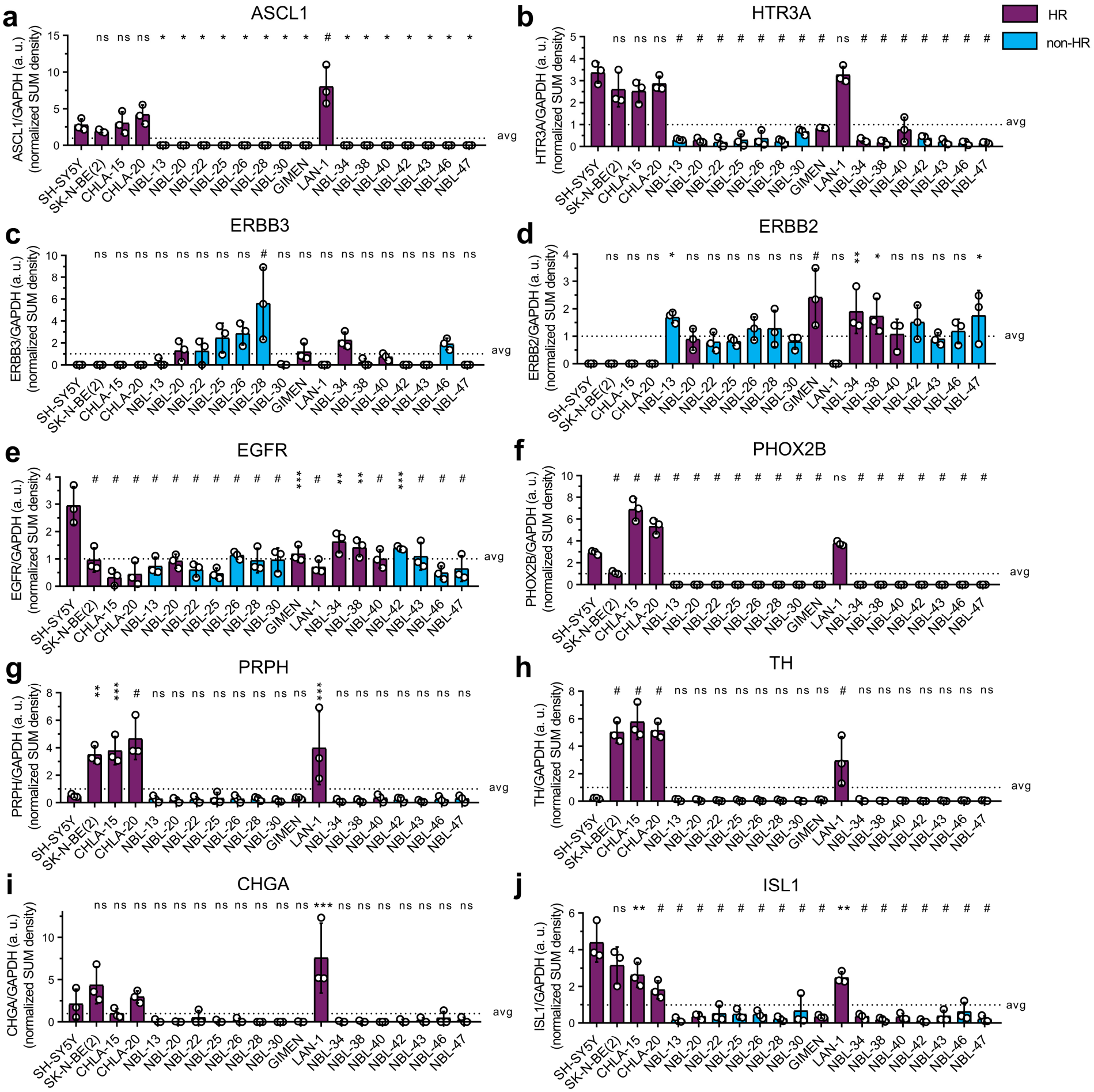
Densitometric analysis of proteins related to sympathoadrenal development among NB cell lines. a-j, Protein expression analyses within a panel of 20 NB cell lines by western blotting. Densitometric quantification of protein levels presented as relative normalized SUM density. Data shown as mean ± SD, biological n = 3. Color legend indicates one of the common clinicopathological characteristics of the cohort – original tumor risk group (HR, high risk; non-HR, low or intermediate risk). Statistically significant differences compared with SH-SY5Y cells were determined by one-way ANOVA followed by Tukey’s post hoc test, *p<0.05, **p<0.01***p<0.001, #p<0.0001, ns, not significant.

**Supplementary Fig. 2.**
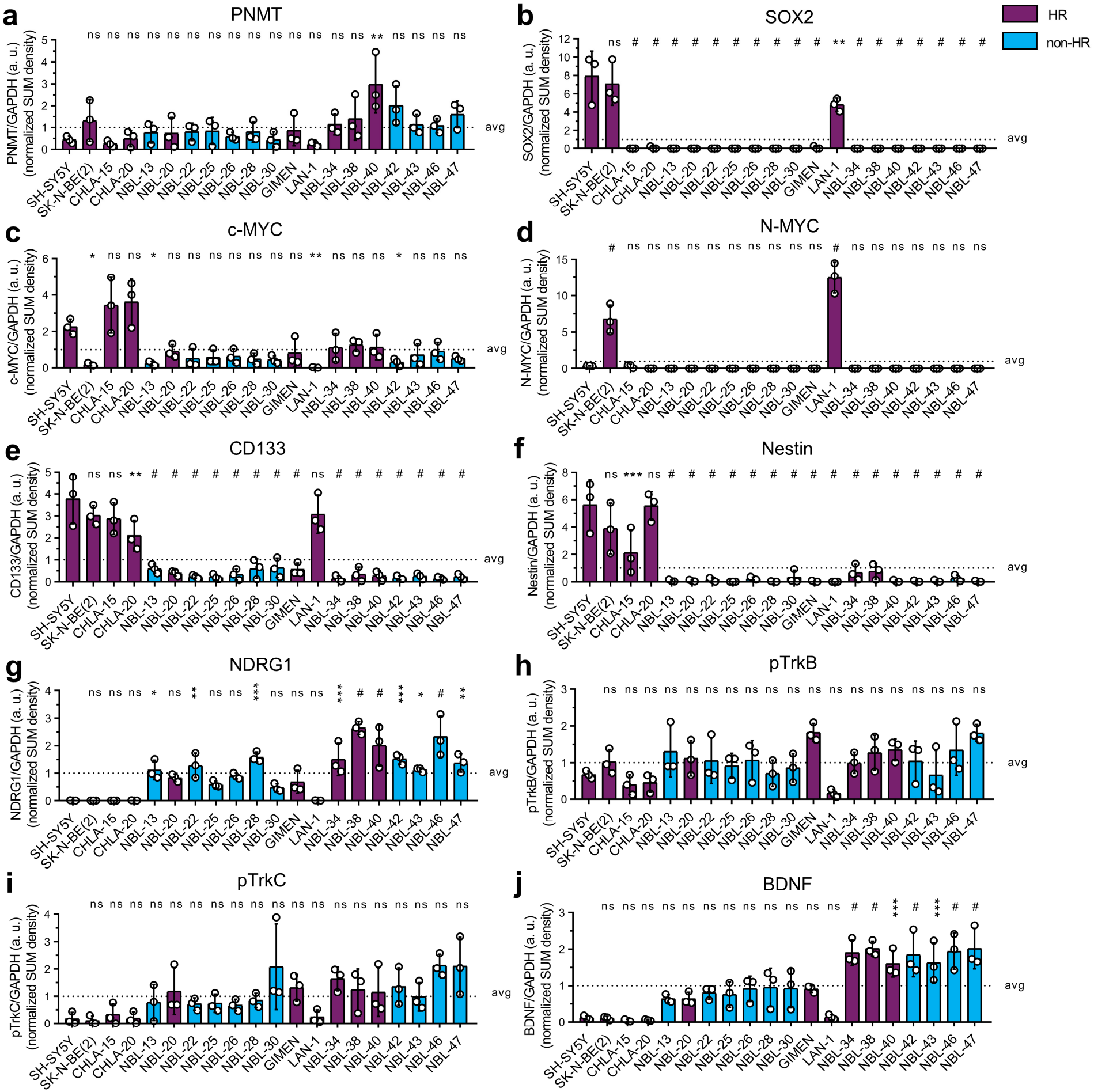
Densitometric analysis of proteins related to sympathoadrenal development, stemness and neurotrophin signaling in NB. a-j, Protein expression analyses within a panel of 20 NB cell lines by western blotting. Densitometric quantification of protein levels presented as relative normalized SUM density. Data shown as mean ± SD, biological n = 3. Color legend indicates one of the common clinicopathological characteristics of the cohort – original tumor risk group (HR, high risk; non-HR, low or intermediate risk). Statistically significant differences compared with SH-SY5Y cells were determined by one-way ANOVA followed by Tukey’s post hoc test, *p<0.05, **p<0.01***p<0.001, #p<0.0001, ns, not significant.

**Supplementary Fig. 3.**
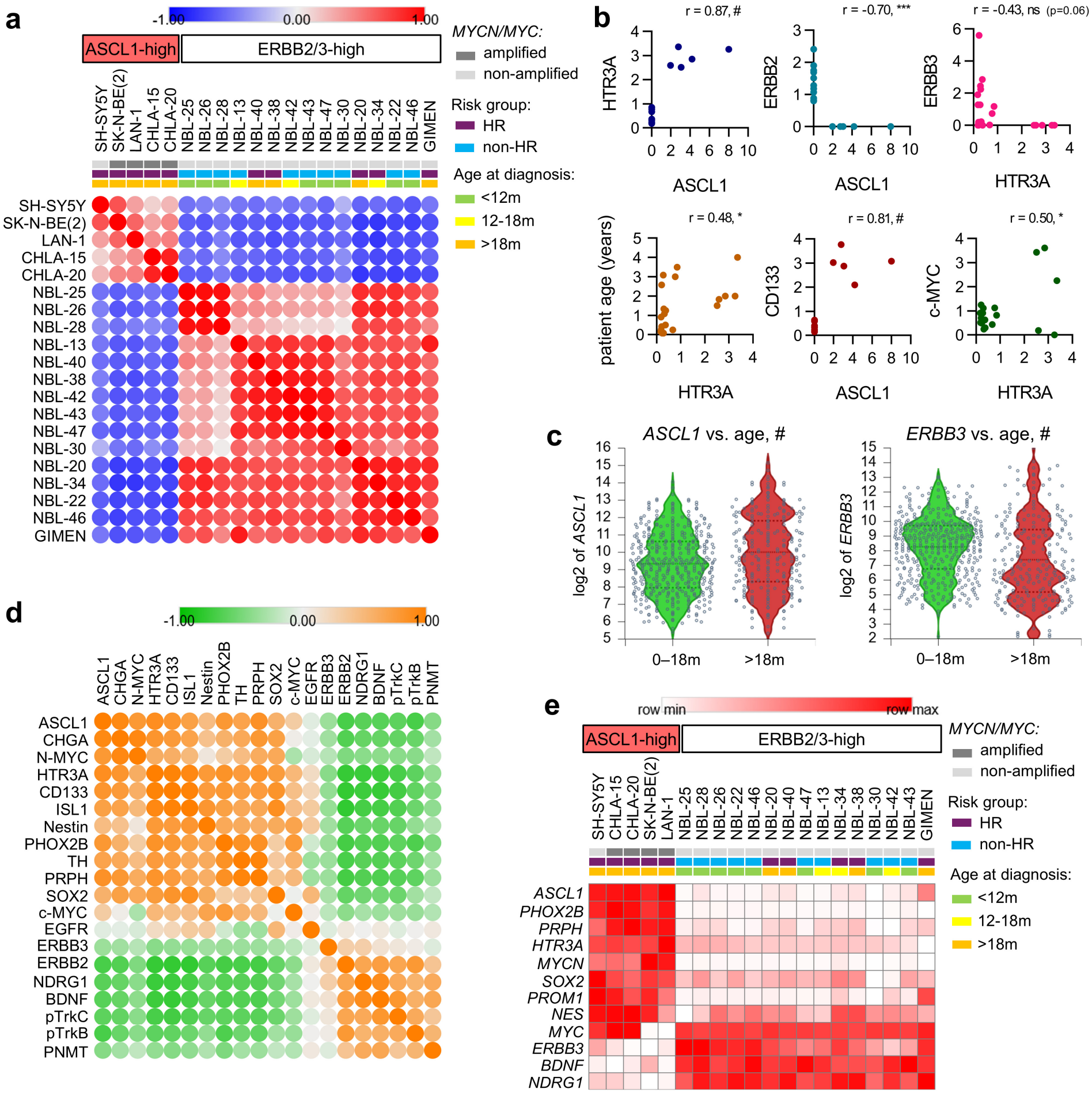
Comprehensive protein and mRNA expression analyses among NB cell lines. **a,** Similarity matrix among panel of 20 NB cell lines, based on protein expression data, biological n = 3. Pearson’s correlation coefficient (r) for each respective pair of cell lines, transformed to color scheme. Cell lines were ordered by hierarchical clustering (one minus Pearson correlation metric, average linkage). **b,** Representative correlations involving ASCL1 and HTR3A, illustrating their associations with developmental (ERBB2/3), stemness-associated (CD133, c-MYC) and clinical (patient age) features. Data points represent mean relative protein expression in individual cell lines (biological n = 3). Pearson’s r is indicated for each plot, *p < 0.05, #p < 0.0001, ns, not significant. **c,** *in silico* data mining analysis of publicly available correlation data between log2-transformed *ASCL1/ERBB3* expression and patient age (R2 platform, bulk RNA-seq, Kocak dataset, n = 649); #p < 0.0001, one-way ANOVA. **d,** Correlation matrix of 20 protein markers, based on relative expression data, biological n = 3. Pearson’s correlation coefficient (r) for each protein pair are transformed to a color scale. Markers were ordered by hierarchical clustering (one minus Pearson correlation metric, average linkage). **e,** Heatmap showing mRNA expression of 12 markers across 20 NB cell lines (qRT-PCR; biological n = 3, technical n = 3). Relative log2 FC values were scaled 0–1 and transformed to a color scale. Cell lines and markers were aligned by hierarchical clustering (one minus Pearson correlation metric, average linkage). Clinicopathological characteristics of the cohort are also indicated.

**Supplementary Fig. 4.**
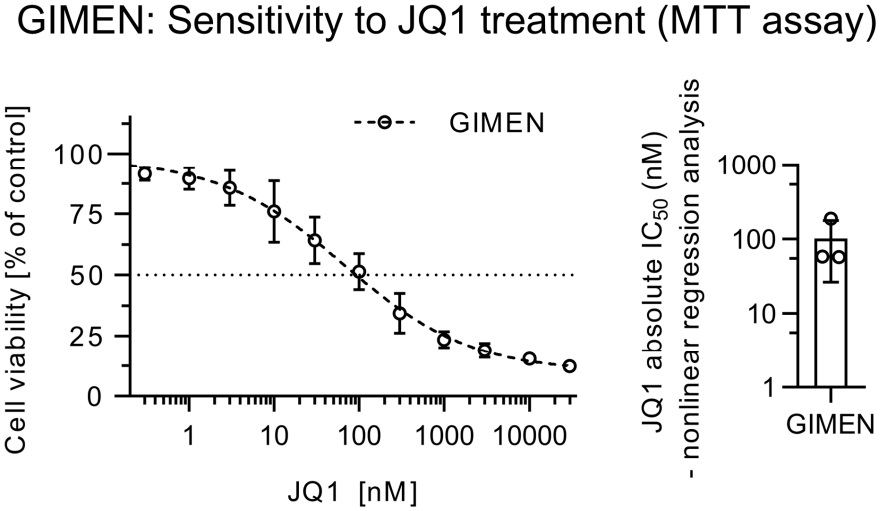
JQ1 treatment in GIMEN cells. JQ1 response of ERBB2/3-high GIMEN cells after 5 days, assessed by MTT. Left, dose–response curve normalized to untreated control (mean ± SD). Right, absolute IC50 value (mean ± SD). Biological n = 3, technical n = 5.

**Supplementary Fig. 5.**
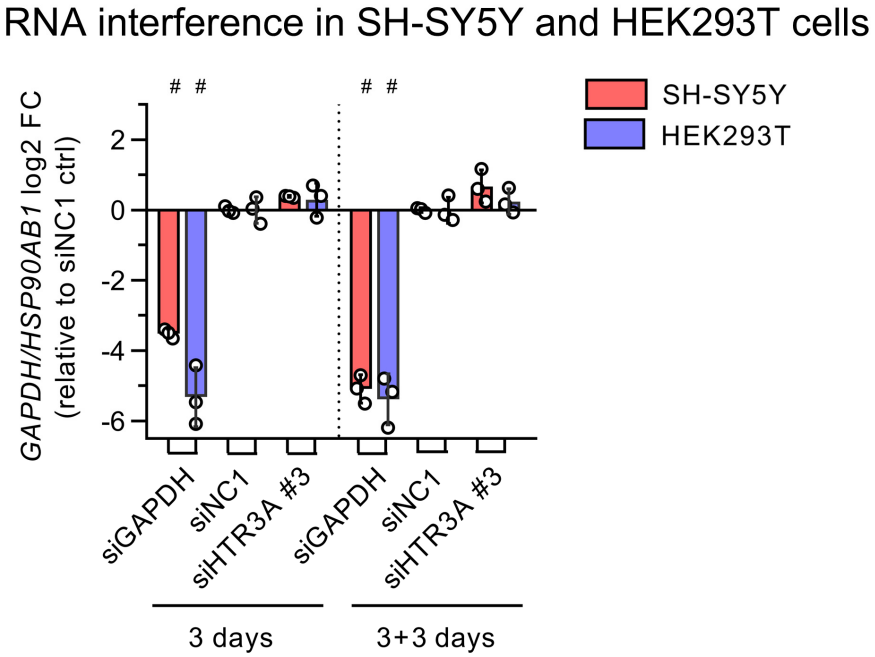
Technical validation of RNA interference. qRT-PCR analysis of *GAPDH* expression following RNA interference in SH-SY5Y and HEK293T control cells, validating the RNA interference approach. Normalized log2 FC values plotted as mean ± SD relative to siNC1 controls (biological n = 3, technical n = 3). Statistically significant differences compared with siNC1 controls were determined by one-way ANOVA followed by Dunnett’s T3 multiple comparisons test, #p < 0.0001, **p < 0.01, ***p < 0.001.

**Supplementary Fig. 6.**
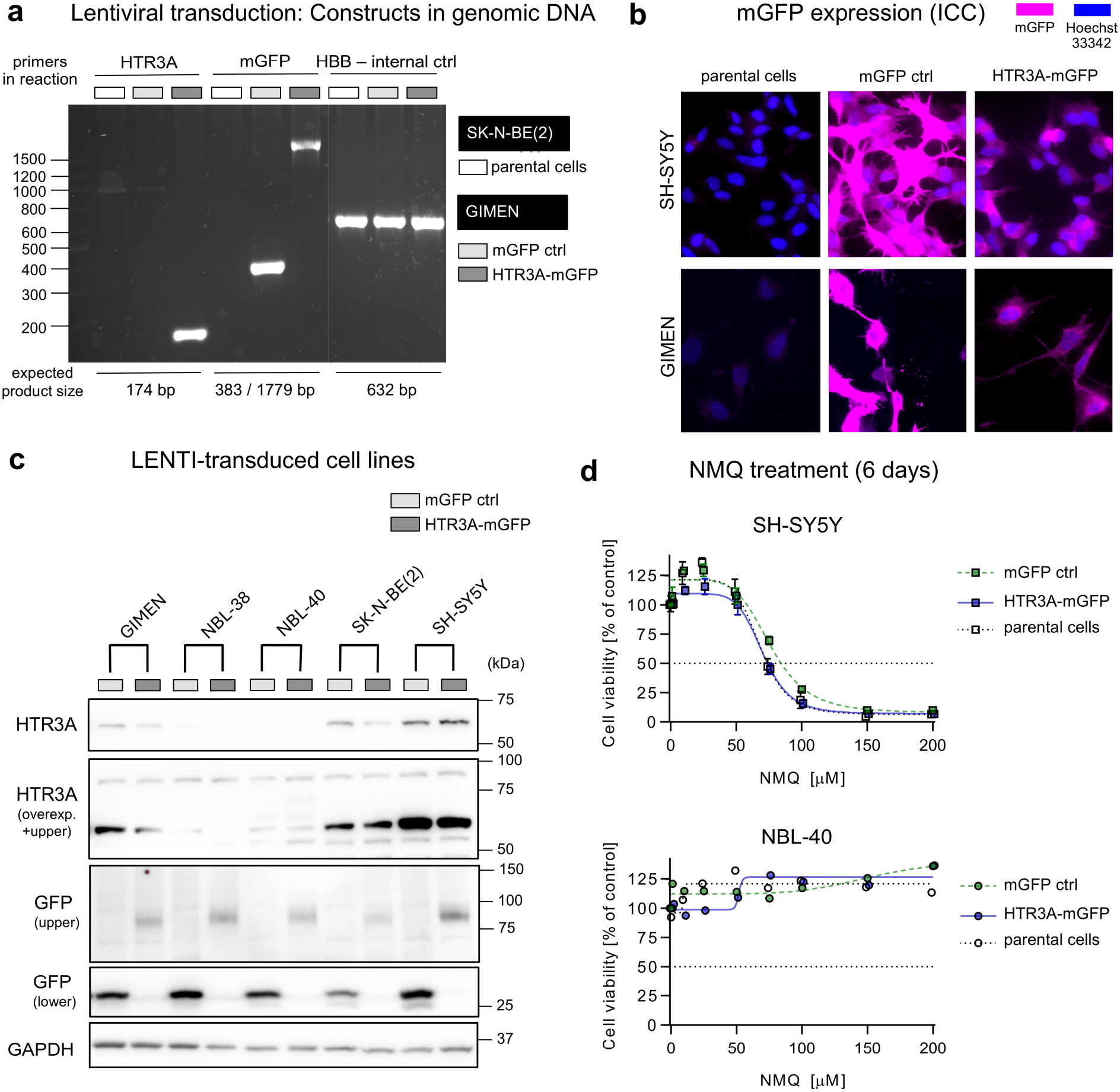
Lentiviral transduction targeting HTR3A in ASCL1-high and ERBB2/3-high NB cell lines. **a,** Representative agarose gel image showing endpoint PCR products confirming the presence of the expected HTR3A and mGFP transgene sequences in genomic DNA of GIMEN cells. **b**, Indirect immunofluorescence staining using fluorophore-conjugated secondary antibodies. GFP fluorescence is shown in magenta and nuclei in blue. Successful transduction with mGFP control particles was confirmed, as well as weak mGFP expression in puromycin-resistant cells transduced with HTR3A expression vector with a GFP-tag (pLenti-C-mGFP-P2A-Puro backbone). Magnification: 1000×. **c,** Western blotting detection showing no increase in HTR3A protein levels in 5 NB cell lines, although mGFP expression was confirmed. Blots are representative of three experiments. **d,** MTT cell viability assay on ASCL1-high SH-SY5Y (top) and ERBB2/3-high NBL-40 (bottom) cells treated with the HTR3A receptor agonist N-methylquipazine dimaleate (NMQ). Dose–response curves after 6-day treatment are shown as mean ± SD relative to untreated controls, biological n = 3 (SH-SY5Y) and n = 1 (NBL-40), respectively; technical n = 5. Note that lentiviral transduction did not significantly alter the cellular response to NMQ.

### SUPPLEMENTARY TABLES

**Supplementary Table 1:** List of patient-derived cell lines.

| **Cell line** | **Risk group** | **Gender** | **Patient status** | **MYCN status** | **Age (months)** | **INRGSS** | **INPC** | **Ploidy (DI)** | **SCAs** | **Site** |
|---|---|---|---|---|---|---|---|---|---|---|
| NBL-13 | LR | M | NED | neg | 13 | L1 | FH | 1 | + | primary |
| NBL-20 | HR | M | AWD | gain | 37 | M | UH | >1 | + | primary |
| NBL-22 | IR | F | NED | neg | 11 | L2 | UH | >1 | + | primary |
| NBL-25 | LR | M | NED | neg | 1 | L1 | FH | 1;2 | - | primary |
| NBL-26 | LR | M | NED | neg | 6 | L1 | FH | >1 | - | primary |
| NBL-28 | LR | M | NED | neg | 1 | L1 | FH | >1 | - | primary |
| NBL-30 | IR | M | NED | neg | 3 | M | FH | >1 | - | primary |
| NBL-34 | HR | F | NED | gain | 16 | M | UH | 1 | + | metastasis |
| NBL-38 | HR | M | NED | MNA | 31 | M | UH | 1 | + | primary |
| NBL-40 | HR | M | AWD | gain | 36 | M | UH | 1 | + | primary |
| NBL-42 | IR | M | AWD | neg | 15 | M | FH | n/a | - | metastasis |
| NBL-43 | IR | M | dead | gain | 5 | M | FH | >1 | + | primary |
| NBL-46 | IR | F | AWD | neg | 2 | M | FH | >1 | + | metastasis |
| NBL-47 | LR | F | NED | neg | 3 | MS | FH | >1 | - | primary |

Risk group was determined by a revised Children's Oncology Group (COG) risk classifier (v2) [1]; AWD, Alive With Disease; DI, DNA Index; F, female; FH, Favorable Histology; HR, high risk; INRGSS, International Neuroblastoma Risk Group Staging System; INPC, International Neuroblastoma Pathology Classification; IR, intermediate risk; LR, low risk; M, male; MNA, *MYCN* amplification; NED, No Evidence of Disease; SCAs, Segmental Chromosomal Aberrations; UH, Unfavorable Histology.

**Supplementary Table 2:**
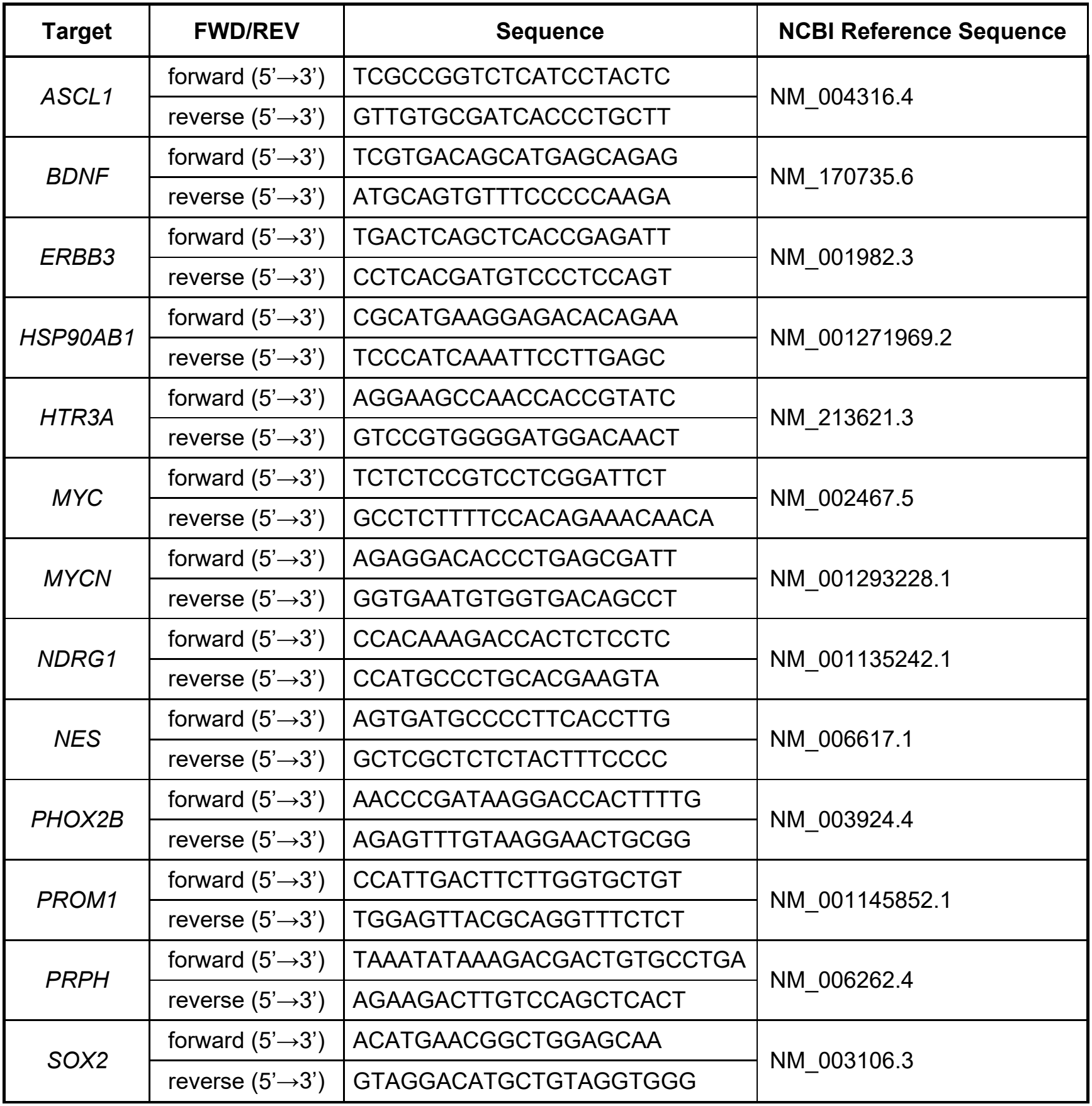
List of primer sequences used for qPCR.

**Supplementary Table 3:**
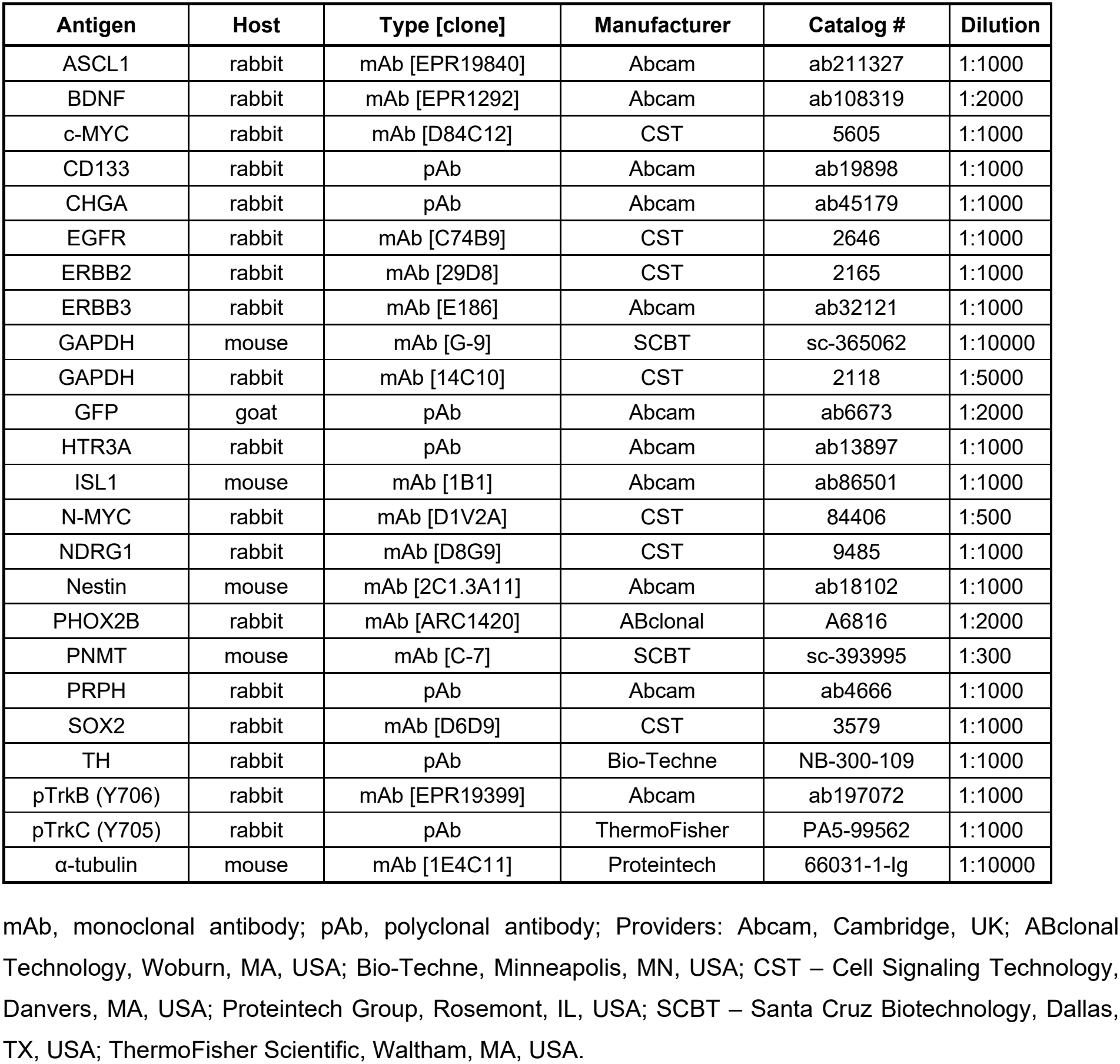
Antibodies used for immunoblotting analysis.

